# Linear-Space, Asymptotically Faster Balanced Minimum Evolution for Million-Taxon Phylogenetics

**DOI:** 10.64898/2026.12.21.775864

**Authors:** Qiyun Zhu

## Abstract

Distance-based phylogenetic inference remains constrained at large scales by a quadratic *O*(*n*^2^) memory barrier for representing and updating pairwise dissimilarities among *n* taxa—a barrier that exact agglomerative methods such as UPGMA and Neighbor Joining (NJ) cannot escape in memory because they mutate pairwise distances in place as clusters merge. The Balanced Minimum Evolution (BME) framework produces highly accurate topologies with strong theoretical consistency guarantees, yet classical BME algorithms (Desper and Gascuel, 2002) incur *two* quadratic memory allocations: the *O*(*n*^2^) input distance matrix *D* and an internal *O*(*n*^2^) matrix Δ of all pairwise balanced subtree distances. Even after recent parallelization in `scikit-bio`, exact taxon-addition BME still required *O*(*n*^2^ log *n*) average-case time and over 1.3 TB of memory on 190,000 bacterial genomes, while exact balanced NNI and SPR tree refinement remained memory-bound by Δ.

Here we re-architect the entire BME phylogenetic pipeline from first principles to eliminate both quadratic matrices. For *de novo* tree construction, we introduce two complementary linear-space engines: (i) **matrix-free exact BME**, which eliminates Δ entirely using only *O*(*n*) distant-2 subtree averages, yields trees mathematically identical to Desper and Gascuel (2002) on any symmetric dissimilarity matrix, and breaks the 24-year *O*(*n*^2^ log *n*) average-case time barrier down to *O*(*n*^2^) on typical phylogenetic trees; and (ii) **bounded-radius sparse BME**, a streaming companion that caches only subtree pairs within topological distance *r* in *O*(*n*) working memory for any fixed *r*, evaluates every pairwise distance strictly once, and achieves *O*(*n*^2^) worst-case time. We next eliminate Δ from post-reconstruction refinement via **matrix-free exact BNNI** (*O*(*n*) working memory) and **heavy-light exact BSPR** (*O*(*n* log *n*) working memory and *O*(*n*^2^) time per round for unbounded exact SPR, accelerated by collision-free simultaneous batch rounds). Finally, we show that the same *O*(*n*) balanced-distance algebra— coupled with matrix-free, on-the-fly distance calculation from sequence alignments, genome sketches, or molecular embeddings—unifies exact fixed-backbone phylogenetic placement, exact BME tree-fusing, and recursive **virtual-anchor divide-and-conquer BME**, which scales to millions of taxa in *O*(*n* log *n*) time and *O*(*n*) memory with exact additive recovery and non-expansive noise propagation. All algorithms are implemented in the open-source Python/Cython package `bmel`.

In systematic simulated DNA benchmarks spanning 100 to 10,000,000 taxa on a single 16-core workstation, matrix-free exact BME reproduces `scikit-bio` and FastME 2.0 topologies identically (nRF = 0.0000) while running 11.7× faster and consuming 583× less peak memory than in-memory double-precision `scikit-bio` BME at *n* = 50,000 (98.5 MiB vs. 56.0 GiB), and completing exact BME plus BNNI at *n* = 100,000 in 4.85 min and 0.40 GiB RAM (3.8× faster and 10.6× less memory than VeryFastTree with default local supports). Combining heavy-light Δ-elimination with collision-free simultaneous batching accelerates isolated BSPR 68×–104× over in-memory exact steepest-descent `scikit-bio` at *n* = 5,000 (while matrix-free BNNI runs 1.8× faster at 33.5× less memory at *n* = 10,000). Across six evaluations over five evolutionary regimes at *n* = 10,000, exact BME plus BNNI and BSPR reduces normalized Robinson–Foulds error 2.5×–3.0× relative to canonical NJ—whose error escalates with *n* while exact BME remains flat—and even *O*(*n* log *n*) virtual-anchor divide-and-conquer outperforms canonical NJ across every 10,000-taxon regime in < 0.5 s while scaling to 1,000,000 taxa in 34–42 s (< 2 GiB RAM at *B* = 5,000–10,000) and 10,000,000 taxa in 8.5–10.8 min (24.4 GiB RAM at *B* = 2,000, trading single-edge hard-partitioning accuracy at extreme scale: nRF = 0.330–0.413).

## 1 Introduction

Modern biological repositories—spanning microbial and viral genomes, ribosomal RNA surveys, protein families, genome sketches, and high-dimensional molecular embeddings—now routinely encompass hundreds of thousands to millions of taxa (Turakhia et al., 2021; McBroome et al., 2021; Hunt et al., 2024; Paysan-Lafosse et al., 2025; Chuvochina et al., 2026; Parks et al., 2026). Reconstructing evolutionary trees at this scale places severe computational demands on phylogenetic inference algorithms. Distance-based methods remain indispensable in this regime, serving both as standalone reconstruction engines for aligned sequences and general non-sequence dissimilarities and as fast generators of starting topologies for maximum likelihood (ML) inference (Price et al., 2010; Wong et al., 2026). Among distance-based criteria, **Balanced Minimum Evolution (BME)** (Pauplin, 2000; Desper and Gascuel, 2002, 2004) combines exceptional theoretical and empirical strengths: it is statistically consistent, corresponds to weighted least squares under exponentially increasing distance variance, provides stronger topological accuracy guarantees than Neighbor Joining (NJ) (Mihaescu et al., 2009; Bordewich and Mihaescu, 2013), and in systematic benchmarks matches or surpasses far costlier ML and Bayesian methods on large trees (Gonnet, 2012; Spirin et al., 2024; Wright, 2026), spurring active efforts to scale BME to massive datasets (Tapo and Zhu, 2026; Bhatt et al., 2026).

Despite these advantages, scaling distance-based phylogenetics to *n* ≥ 10^5^ taxa is fundamentally constrained by a **quadratic** *O*(*n*^2^) **memory barrier** for representing and manipulating pairwise dissimilarities. Recent million-taxon frameworks across phylogenetics largely bypass classical scaling limits through localized heuristic decompositions—including divide-and-conquer partitioning, recursive bipartitioning, and multi-scale windowed optimization—often paired with specialized tree encodings or GPU acceleration (Balaban et al., 2024; Walia et al., 2026; Rahman et al., 2026; Bhatt et al., 2026), whereas asymptotic complexity improvements to *exact, global* classical inference algorithms remain rare. Classical agglomerative clustering algorithms—from UPGMA (Gronau and Moran, 2007) to NJ (Saitou and Nei, 1987) and its accelerated variants (Simonsen et al., 2008; Wang et al., 2023; Clausen, 2023)—merge arbitrary clusters globally and update inter-cluster distances in place, trapping every in-memory exact agglomerative method at Θ(*n*^2^) RAM (while external-memory tools such as NINJA (Wheeler, 2009) and MC-UPGMA (Loewenstein et al., 2008) lower peak RAM only by streaming across Θ(*n*^2^) disk storage). Conversely, heuristic NJ variants that avoid dense storage—such as Sparse NJ (Kurt et al., 2024) and profile-based NJ (Price et al., 2010)—either incur substantial topological accuracy loss, retain superlinear working space, or apply only to aligned sequences.

In Desper and Gascuel (2002), the authors introduced greedy taxon-addition BME alongside balanced nearest neighbor interchange (BNNI), later paired with balanced subtree pruning and regrafting (BSPR) in FastME 2.0 (Hordijk and Gascuel, 2005; Lefort et al., 2015). Recently, Tapo and Zhu (2026) substantially accelerated taxon-addition BME in `scikit-bio` (Aton et al., 2026) through flattened array tree representations and parallelized distance updates—achieving up to 82× speedup over FastME and showing on 189,801 bacterial genomes that BME outperforms rapid NJ in runtime, balanced tree length, ML log-likelihood, and reference-tree congruence. Yet classical BME actually confronts *two* quadratic memory walls:

1. **The internal subtree-distance matrix** Δ (*O*(*n*^2^) **working memory):** Classical BME, BNNI, and BSPR allocate and update an *O*(*n*^2^) matrix Δ storing the balanced average distance between every pair of disjoint subtrees. In fact, Desper and Gascuel (2002) explicitly stated that exact taxon-addition BME requires keeping the full matrix Δ throughout tree building (in contrast to ordinary least-squares taxon addition, which requires only adjacent subtree averages). At *n* = 190,000 taxa, Δ alone requires ∼ 1.1 TB in double precision (∼ 550 GB stored in triangular layout), while maintaining Δ imposes an *O*(*n*^2^ log *n*) average-case (and *O*(*n*^3^) worst-case) time bottleneck.
2. **The input distance matrix** *D* (*O*(*n*^2^) **input memory and I/O):** Precomputing and storing an *n* × *n* pairwise distance matrix *D* requires 288 GB at *n* = 190,000 and 8 TB at *n* = 10^6^; in Tapo and Zhu (2026), reading a large binary distance matrix from disk dominated total runtime. Crucially, unlike agglomerative methods such as UPGMA and NJ, taxon-addition BME treats *D* as strictly *read-only*, making exact on-the-fly distance evaluation structurally feasible once Δ is removed.

In this paper, we revisit the mathematical foundations of BME to ask whether the *O*(*n*^2^) matrix Δ is truly necessary for exact tree construction and refinement, and how far BME can scale once both Δ and *D* are eliminated. Our answer restructures the entire BME pipeline around a single linear-space (*O*(*n*)) invariant—the distant-2 balanced subtree averages ***δ***_2_ (Figure 1)—yielding five connected contributions implemented in the open-source Python/Cython package `bmel`:

1. **Single-pass space lower bound and two complementary linear-space BME engines (Section 3):** We prove an Ω(*n*^2^) information-theoretic space lower bound showing that exact taxon-addition BME cannot be performed in a single streaming pass over *D*. Guided by this dichotomy, we introduce: (a) **matrix-free exact BME**, which eliminates Δ entirely (*O*(*n*) working memory), reproduces the exact topology and branch lengths of Desper and Gascuel (2002) on any symmetric matrix *D*, and reduces average-case time from *O*(*n*^2^ log *n*) to *O*(*n*^2^) on Yule–Harding trees; and (b) **bounded-radius sparse BME**, a single-pass streaming companion that caches only subtree pairs within topological distance *r* in *O*(*n*) memory for any fixed *r*, reads every pairwise distance strictly once, and guarantees *O*(*n*^2^) worst-case time.
2. **Linear- and near-linear-space exact tree refinement (Section 4):** We eliminate Δ from post-reconstruction refinement via **matrix-free exact BNNI** (*O*(*n*) memory using distant-2 and distant-3 subtree averages) and **heavy-light exact BSPR** (*O*(*n* log *n*) memory and *O*(*n*^2^) time per round for unbounded exact BSPR), complemented by bounded-radius regraft search and collision-free simultaneous batch rounds (Guindon and Gascuel, 2003) protected by an exact tree-length rollback guard.
3. **Unified BME workflows—placement, tree-fusing, and** *O*(*n* log *n*) **divide-and-conquer (Section 5):** Pairing read-only on-the-fly distance calculation with the same *O*(*n*) ***δ***_2_ algebra yields three direct extensions without materializing *D*: exact fixed-backbone phylogenetic placement, exact BME tree-fusing via a telescoping internal-clade identity to mitigate taxon-order dependence, and recursive **virtual-anchor divide-and-conquer BME**, which scales to millions of taxa in *O*(*n* log *n*) time and *O*(*n*) memory with exact additive recovery and non-expansive noise propagation.
4. **Systematic scalability and accuracy validation (Section 6):** We benchmark runtime, process-isolated peak memory, multi-core scaling, refinement speedup, and ground-truth topological accuracy across simulated DNA datasets from *n* = 100 to 10,000,000 taxa spanning diverse substitution models, sequence lengths, divergence rates, and tree-balance regimes against FastME 2.0 (Lefort et al., 2015), the latest parallel scikit-bio implementation (`bme, nni, spr`, and canonical `nj`; Tapo and Zhu, 2026; Aton et al., 2026), and VeryFastTree (Piñeiro and Pichel, 2024).
5. **Portable open-source implementation (Section 8):** We separate core mathematical principles from software engineering, detailing the lazy distance interface, optimized alignment distance kernels, parallel tree traversals, and input hygiene implemented in `bmel`.

**Figure 1:**
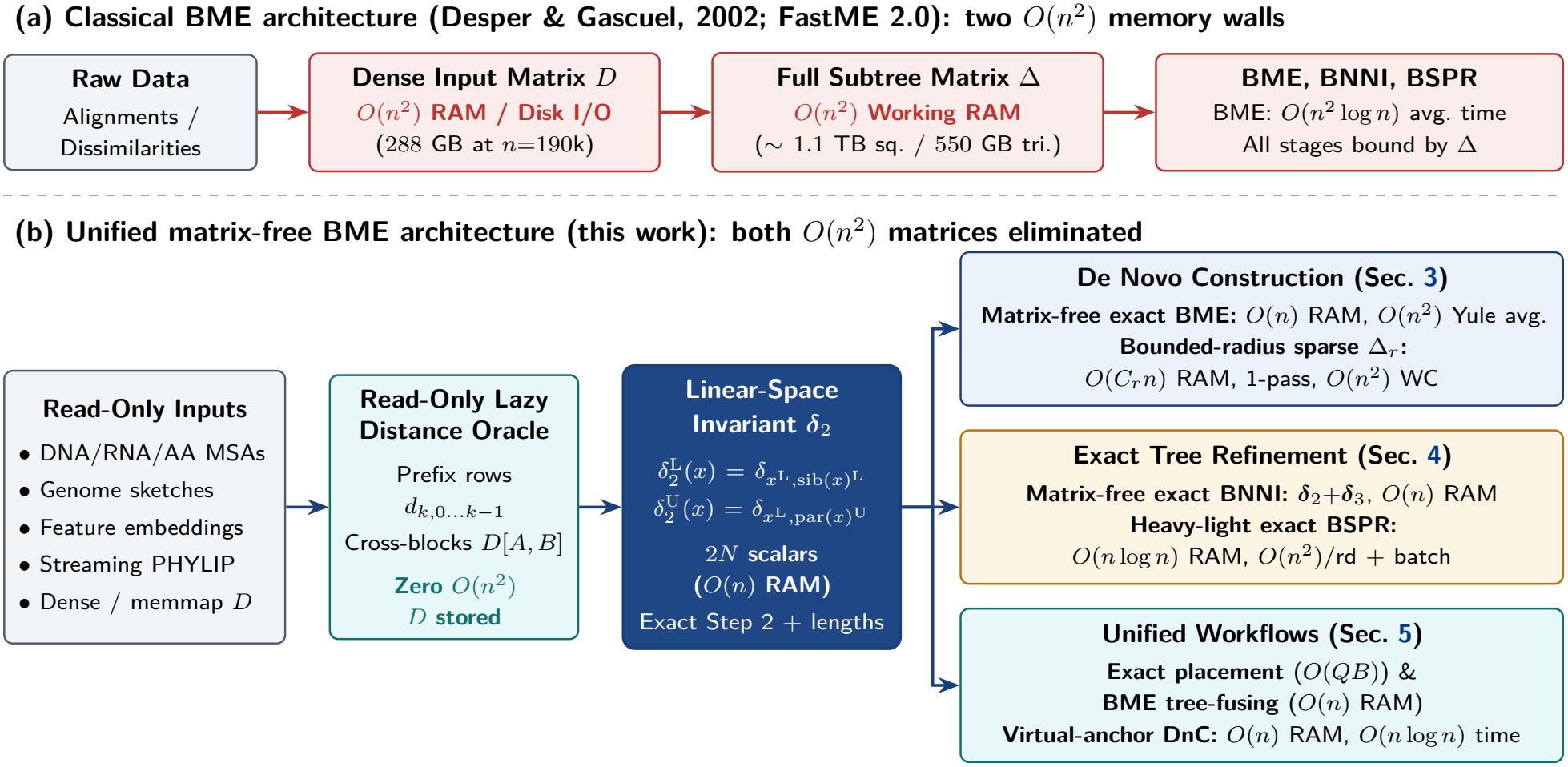
Architectural shift from classical quadratic-memory BME to the unified linear-space framework. **(a)** Classical BME implementations (Desper and Gascuel, 2002; Lefort et al., 2015; Tapo and Zhu, 2026) materialize both the *n* × *n* input matrix *D* and the internal subtree-distance matrix Δ, incurring *O*(*n*^2^) working RAM across construction and refinement and *O*(*n*^2^ log *n*) average-case insertion time. **(b)** Because taxon-addition BME treats *D* as strictly read-only, coupling an on-the-fly lazy distance oracle with the *O*(*n*) distant-2 subtree-distance invariant 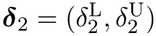 eliminates both quadratic matrices while unifying *de novo* tree construction, exact BNNI/BSPR refinement, fixed-backbone placement, tree-fusing, and *O*(*n* log *n*) virtual-anchor divide-and-conquer.

## 2 Preliminaries and Notation

To maintain continuity with our preceding parallelization study (Tapo and Zhu, 2026) and the foundational BME literature (Pauplin, 2000; Desper and Gascuel, 2002; Hordijk and Gascuel, 2005), we adopt consistent mathematical notation throughout this manuscript (summarized in Table 1).

**Table 1:**
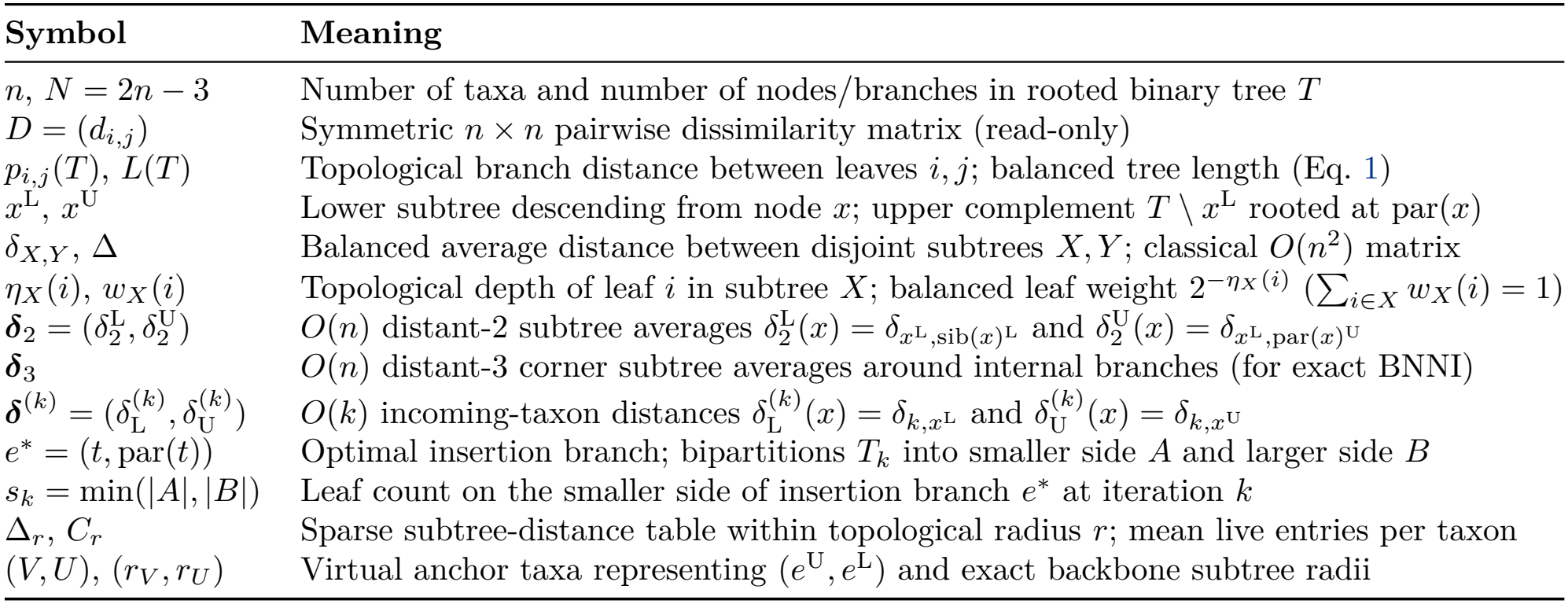
Core mathematical notation used throughout this manuscript (aligned with Tapo and Zhu (2026)).

| **Symbol** | **Meaning** |
|---|---|
| *n*, *N* = 2*n* − 3 | Number of taxa and number of nodes/branches in rooted binary tree *T* |
| *D* = (*d*<sub>*i*,*j*</sub>) | Symmetric *n* × *n* pairwise dissimilarity matrix (read-only) |
| *p*<sub>*i*,*j*</sub>(*T*), *L*(*T*) | Topological branch distance between leaves *i*, *j*; balanced tree length (Eq. 1) |
| *x*<sup>L</sup>, *x*<sup>U</sup> | Lower subtree descending from node *x*; upper complement *T* \ *x*<sup>L</sup> rooted at par(*x*) |
| *δ*<sub>*X*,*Y*</sub>, Δ | Balanced average distance between disjoint subtrees *X*, *Y*; classical *O*(*n*<sup>2</sup>) matrix |
| *η*<sub>*X*</sub>(*i*), *w*<sub>*X*</sub>(*i*) | Topological depth of leaf *i* in subtree *X*; balanced leaf weight 2<sup>−*η*<sub>*X*</sub>(*i*)</sup> (∑<sub>*i*∈*X*</sub> *w*<sub>*X*</sub>(*i*) = 1) |
| ***δ***<sub>2</sub> = (*δ*<sub>2</sub><sup>L</sup>, *δ*<sub>2</sub><sup>U</sup>) | *O*(*n*) distant-2 subtree averages *δ*<sub>2</sub><sup>L</sup>(*x*) = *δ*<sub>*x*<sup>L</sup>,sib(*x*)<sup>L</sup></sub> and *δ*<sub>2</sub><sup>U</sup>(*x*) = *δ*<sub>*x*<sup>L</sup>,par(*x*)<sup>U</sup></sub> |
| ***δ***<sub>3</sub> | *O*(*n*) distant-3 corner subtree averages around internal branches (for exact BNNI) |
| ***δ***<sup>(*k*)</sup> = (*δ*<sub>L</sub><sup>(*k*)</sup>, *δ*<sub>U</sub><sup>(*k*)</sup>) | *O*(*k*) incoming-taxon distances *δ*<sub>L</sub><sup>(*k*)</sup>(*x*) = *δ*<sub>*k*,*x*<sup>L</sup></sub> and *δ*<sub>U</sub><sup>(*k*)</sup>(*x*) = *δ*<sub>*k*,*x*<sup>U</sup></sub> |
| *e*<sup>\*</sup> = (*t*, par(*t*)) | Optimal insertion branch; bipartitions *T*<sub>*k*</sub> into smaller side *A* and larger side *B* |
| *s*<sub>*k*</sub> = min(\|*A*\|, \|*B*\|) | Leaf count on the smaller side of insertion branch *e*<sup>\*</sup> at iteration *k* |
| Δ<sub>*r*</sub>, *C*<sub>*r*</sub> | Sparse subtree-distance table within topological radius *r*; mean live entries per taxon |
| (*V*, *U*), (*r*<sub>*V*</sub>, *r*<sub>*U*</sub>) | Virtual anchor taxa representing (*e*<sup>U</sup>, *e*<sup>L</sup>) and exact backbone subtree radii |

### 2.1 The Balanced Minimum Evolution Criterion and Branch Lengths

Let *T* be an unrooted, strictly bifurcating (binary) phylogenetic tree on *n* taxa {0, 1, …, *n* − 1}, and let *D* = (*d*_*i,j*_) be a symmetric *n* × *n* pairwise dissimilarity matrix with finite entries. Pauplin (2000) showed that the balanced total tree length of *T* is given directly in terms of *D* by

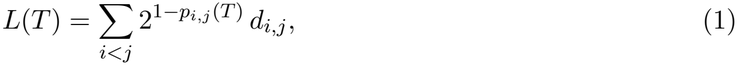

where *p*_*i,j*_(*T* ) is the topological path length (number of branches) separating leaves *i* and *j* in *T* . The Balanced Minimum Evolution Problem (BMEP) seeks the binary topology *T* minimizing *L*(*T* ) (Desper and Gascuel, 2002; Catanzaro et al., 2012).

For any two disjoint subtrees *X* and *Y* of *T*, their **balanced average distance** *δ*_*X,Y*_ is defined recursively so that sibling subtrees receive equal weight regardless of leaf count:

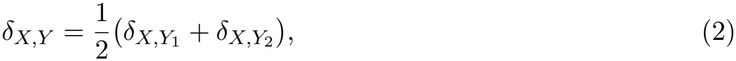

where *Y*_1_ and *Y*_2_ are the two basal subtrees of *Y*, with base case *δ*_*i,j*_ = *d*_*i,j*_ when *X* = {*i*} and *Y* = {*j*} are single leaves. Equivalently, let *η*_*X*_(*i*) denote the topological depth (number of branches) of leaf *i* ∈ *X* from the root of *X*, and define the balanced leaf weight 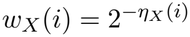 . Starting with total weight 1 at the root of *X* and halving equally at every internal bifurcation guarantees that *∑*_*i*∈*X*_ *w*_*X*_(*i*) = 1 for every binary subtree *X* (Pauplin, 2000; Semple and Steel, 2004). Expanding Eq. (2) down to the leaves therefore yields

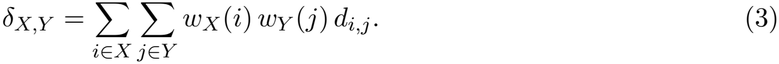

Two structural properties of Eq. (3) underpin all subsequent derivations: (1) the weights *w*_*X*_(*i*) depend strictly on tree topology, not on *D*; and (2) because *w*_*X*_(*i*) > 0 and *∑*_*i*∈*X*_ *w*_*X*_(*i*) = 1, *δ*_*X,Y*_ is a weighted average (a convex combination) of pairwise distances across *X* × *Y* .

Pauplin (2000) and Desper and Gascuel (2002) also derived closed-form **balanced branch length** formulas whose sum over all 2*n* − 3 branches equals *L*(*T* ) exactly:

- For an **external branch** connecting leaf *x* to an internal vertex whose other two incident subtrees are *A* and *B*:

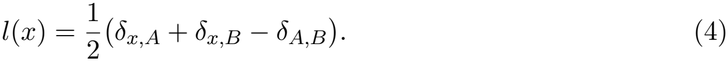
- For an **internal branch** *e* separating subtrees (*A, B*) at one endpoint from (*C, D*) at the other endpoint:

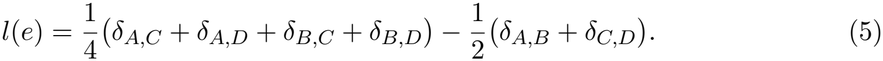

### 2.2 Rooted Representation and Classical Taxon-Addition BME

Although *T* is mathematically unrooted, it is convenient to root *T* at taxon 0 by absorbing leaf 0 into the root vertex 0 (Desper and Gascuel, 2002; Tapo and Zhu, 2026). The resulting strictly binary rooted tree has *N* = 2*n* − 3 nodes (*n* − 1 leaves for taxa 1, …, *n* − 1 and *n* − 2 internal nodes), with each node *x* uniquely identifying the branch connecting *x* to its parent par(*x*) and carrying depth *η*_*x*_ from root 0. Every node *x* partitions *T* into two complementary subtrees:

- the **lower subtree** *x*^L^, descending from *x*; and
- the **upper subtree** *x*^U^ = *T* \ *x*^L^, branching upward from par(*x*) (with basal children sib(*x*)^L^ and par(*x*)^U^).

By convention, 0^U^ = {0} is the absorbed root taxon and 0^L^ is the remainder of the tree.

Classical greedy taxon-addition BME (Desper and Gascuel, 2002) starts from the unique 3-taxon tree *T*_3_ on {0, 1, 2} and iteratively inserts taxon *k* = 3, …, *n* − 1 into the *k*-taxon tree *T*_*k*_ to minimize the resulting balanced tree length *L*(*T*_*k*+1_). In classical implementations (Desper and Gascuel, 2002; Lefort et al., 2015; Tapo and Zhu, 2026), an *N* × *N* matrix Δ stores *δ*_*X,Y*_ for every pair of disjoint subtrees. Each iteration *k* executes four steps:

1. **Step 1 (Incoming taxon distances):** Compute the balanced average distances from taxon *k* to every lower and upper subtree of *T*_*k*_, collected in the pair of *O*(*k*) vectors

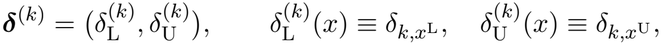

in *O*(*k*) time using one bottom-up and one top-down pass of Eq. (2).
2. **Step 2 (Optimal branch search):** Traverse *T*_*k*_ to evaluate the exact tree-length change for inserting *k* on every branch, using the incremental transition across an internal vertex *x* with incident subtrees *A, B, C* (Desper and Gascuel, 2002):

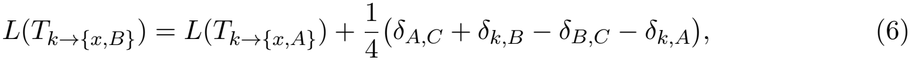

and select the globally minimizing insertion branch *e*^*^ = (*t*, par(*t*)).
3. **Step 3 (Subtree-distance update):** After placing *k* on *e*^*^, update every affected pair (*X, Y* ) in Δ where taxon *k* enters subtree *Y* :

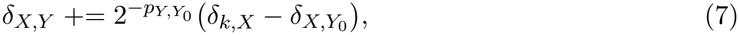

where *Y*_0_ is the subtree on the further side of *e*^*^ relative to *Y* and 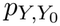 is the post-insertion topological path length from the root of *Y* to *Y*_0_.
4. **Step 4 (Topology update):** Subdivide *e*^*^ by inserting a new internal link node and leaf *k* into *T*_*k*_ to form *T*_*k*+1_.

### 2.3 The *O*(*n*) **Distant-2 Subtree-Distance Invariant *δ***_2_

Inspecting Eq. (6) reveals a pivotal structural fact: evaluating *every* candidate insertion branch in Step 2 queries only pairs of disjoint subtrees separated by topological distance 2 (i.e., incident to the same internal vertex). We collect these *O*(*n*) **distant-2 balanced average distances** in a pair of vectors 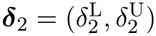, storing just two numbers for every non-root node *x* ≥ 1:

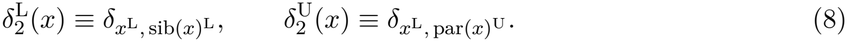

Sibling nodes share 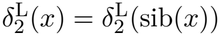 . For any non-root node *x* with parent *p* = par(*x*) and sibling *s* = sib(*x*), Eq. (6) rewrites directly in terms of ***δ***_2_ and ***δ***^(*k*)^ alone (dropping the constant factor 1*/*4 during minimization):

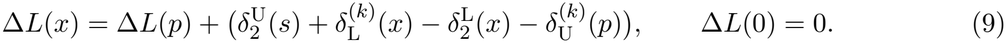

Furthermore, applying the dyadic averaging identity Eq. (2) to the four distant-3 terms in Eq. (5) collapses all 2*n* − 3 exact Pauplin balanced branch lengths directly onto ***δ***_2_ in *O*(*n*) time without any distant-3 table or Δ matrix (denoting the two children of an internal node *x* by left(*x*) and right(*x*); derivation in Supplementary Note S1):

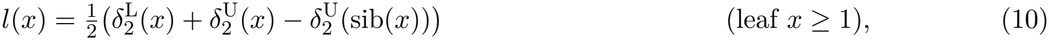

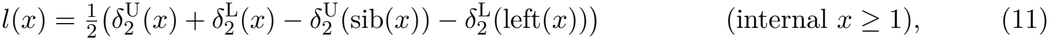

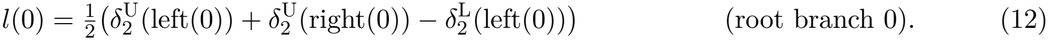

Consequently, the *sole* reason classical BME allocated the *O*(*n*^2^) matrix Δ was to evaluate 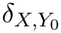 during the Step 3 update (Eq. 7).

## 3 Linear-Space Exact and Streaming BME Tree Construction

A natural question arises directly from Section 2: since Step 2 (Eq. 9) and final balanced branch lengths (Eqs. 10–12) depend solely on the *O*(*n*) distant-2 vectors ***δ***_2_, can we discard Δ and update ***δ***_2_ on the fly while reading each row of *D* only once? We first prove that the answer is strictly *no* for exact single-pass streaming, and then show how this structural dichotomy directly yields two complementary linear-space construction engines.

### 3.1 Why Exact Single-Pass Streaming BME Requires Ω(*n*^2^) Memory

In ordinary least-squares taxon addition (GME; Desper and Gascuel, 2002), every leaf in a subtree *X* carries uniform weight 1*/*|*X*|, so the average distance between two disjoint subtrees collapses to a single scalar sum that can be maintained in *O*(*n*) memory in one streaming pass over *D*. Why does BME behave fundamentally differently?

The structural reason is that **future taxon insertions inside a subtree reweight its internal leaves non-uniformly**: inserting taxon *k* next to leaf *i* ∈ *X* halves leaf *i*’s balanced weight *w*_*X*_(*i*) while leaving all other leaves in *X* unchanged. Consequently, any single-pass algorithm that discards past rows of *D* cannot anticipate how future insertions will shift the relative weights of individual pairwise entries *d*_*i,j*_.

#### Concrete 5-taxon counterexample

Consider the 5-taxon unrooted binary tree *T*_5_ = ((1, 2), 3, (4, 5)). It possesses 3(5 − 2) = 9 distinct distant-2 subtree averages in ***δ***_2_, whereas *D* contains 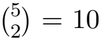pairwise distances—one more degree of freedom than ***δ***_2_ can encode. Perturb *D* by adding +*ε* to *d*_1,4_ and *d*_2,5_ while subtracting −*ε* from *d*_1,5_ and *d*_2,4_. In *T*_5_, leaves 4 and 5 are siblings carrying equal weight 1*/*2, so every distant-2 average involving {4, 5} sees (+*ε* − *ε*)*/*2 = 0; all 9 entries of ***δ***_2_ remain *identically unchanged*. Now insert taxon 6 onto the terminal branch leading to leaf 5, breaking the symmetry between leaf 4 (weight 1*/*2) and leaf 5 (weight 1*/*4). The true balanced distance from leaf 1 to the upper subtree {3, 4, 5, 6} shifts by 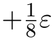, whereas from leaf 2 it shifts by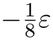. Any algorithm that retained only ***δ***_2_ and discarded *D* cannot distinguish +*ε* from −*ε*, and an adversary can choose taxon 7’s distances so that this 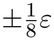 shift flips taxon 7’s optimal insertion branch.

Generalizing this cherry-cancellation perturbation across a balanced bipartition (*A, B*) of *T*_2*m*_ (even on strictly positive metrics with *O*(log *n*)-bit entries) establishes a formal information-theoretic barrier (proof in Supplementary Note S2):

##### Theorem 1

(Single-Pass Streaming Space Lower Bound). *Any algorithm that processes a symmetric n* × *n matrix D in a single pass (reading row k’s prefix d*_*k*,0_, …, *d*_*k,k*−1_ *at step k and discarding past rows) and reproduces the exact distant-2 subtree averages* ***δ***_2_ *(or the exact Desper–Gascuel taxon-addition BME tree) requires* Ω(*n*^2^) *bits of working memory*.

Theorem 1 defines a clean algorithmic fork:

- If we retain *read-only* access to *D* (stored in memory, memory-mapped from disk, or evaluated on demand from raw alignments or feature tables via a lazy distance interface), we can achieve **100% exact BME in** *O*(*n*) **working memory** by revisiting only a small subset of rows of *D* at each insertion (Section 3.2).
- If we require **strictly one pass** over *D* (e.g., streaming a compressed distance file from disk or minimizing distance evaluations on very wide alignments), we must truncate distant updates beyond a bounded topological radius *r*, where each omitted update carries exponentially decaying weight at most 2^−*r*^ (Section 3.3).

### 3.2 Matrix-Free Exact BME: *O*(*n*) Working Memory and *O*(*n*^2^) Average-Case Time

#### The smaller-side bipartition invariance

Suppose taxon *k* is inserted onto the optimal branch *e*^*^ = (*t*, par(*t*)) of the *k*-taxon tree *T*_*k*_. Removing *e*^*^ partitions *T*_*k*_ into two complementary subtrees: the lower side *T*_low_ = *t*^L^ and the upper side *T*_up_ = *t*^U^. Recall the classical Step 3 update in Eq. (7): 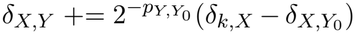 In Desper and Gascuel (2002), evaluating 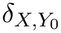 for arbitrary subtree pairs (*X, Y* ) required maintaining the full *O*(*n*^2^) matrix Δ.

Now restrict the update *strictly* to the distant-2 pairs in ***δ***_2_. Consider *any* node *u* lying inside *T*_up_. Relative to *u*, the insertion branch *e*^*^ always lies in the direction of *T*_low_, so the far-side subtree *Y*_0_ in Eq. (7) is *always the same single subtree Y*_0_ = *T*_low_. Symmetrically, for every node *u* lying strictly inside *T*_low_, the far-side subtree is *always Y*_0_ = *T*_up_.

Therefore, updating *every affected entry* of ***δ***_2_ exactly never requires arbitrary subtree-pair distances *δ*_*X,Y*_ —it requires only two *O*(*k*) vectors:

1. 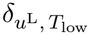 for all nodes *u* in *T*_up_ (plus 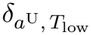 along the spine from *t* to root 0); and
2. 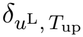for all nodes *u* strictly inside *T*_low_.

#### Two algorithmic regimes: external fast path (*s*_*k*_ = 1) and smaller-side cross-block pass (*s*_*k*_ > 1)

Let *A* denote whichever side of *e*^*^ contains *fewer* leaves, and *B* the larger side (Figure 2a), with smaller-side leaf count

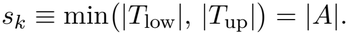

- **External-edge fast path (***s*_*k*_ = 1): Whenever *e*^*^ is a terminal branch (either *T*_low_ = {*j*_0_} is a single leaf, or *e*^*^ is the root branch with *T*_up_ = {0}), side *A* has no internal nodes, and for every leaf *i* ∈ *B*, 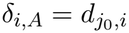 is simply a single row of *D*. No matrix–vector multiplication is needed: a single *O*(*k*) bottom-up pass over *B* (plus a short top-down pass along the spine from root 0 to par(*t*) for 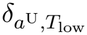 ) propagates 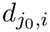 via Eq. (2) and updates every affected entry of ***δ***_2_ via Eq. (7).
- **Internal-edge path (***s*_*k*_ > 1): Using Eq. (3), compute the balanced leaf weights 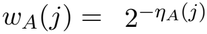 for the *s*_*k*_ leaves *j* ∈ *A* and 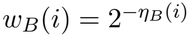 for the *k* − *s*_*k*_ leaves *i* ∈ *B* in *O*(*k*) time. In a single pass over the *s*_*k*_ × (*k* − *s*_*k*_) cross-block *D*[*A, B*], compute both cross-boundary leaf vectors simultaneously via matrix–vector multiplication:

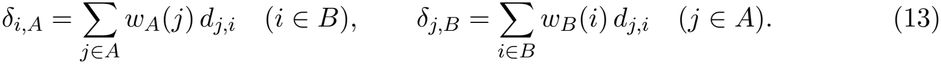

One *O*(*k*) bottom-up pass over *B* and *A*—together with a top-down pass along the spine from root 0 to par(*t*) for 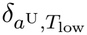 —propagates *δ*_*i,A*_ and *δ*_*j,B*_ to all internal subtrees and updates every affected entry of ***δ***_2_ via Eq. (7). The newly created entries of ***δ***_2_ at the insertion link node and leaf *k* are initialized in *O*(1) time from ***δ***^(*k*)^ and pre-update ***δ***_2_ values.

**Figure 2:**
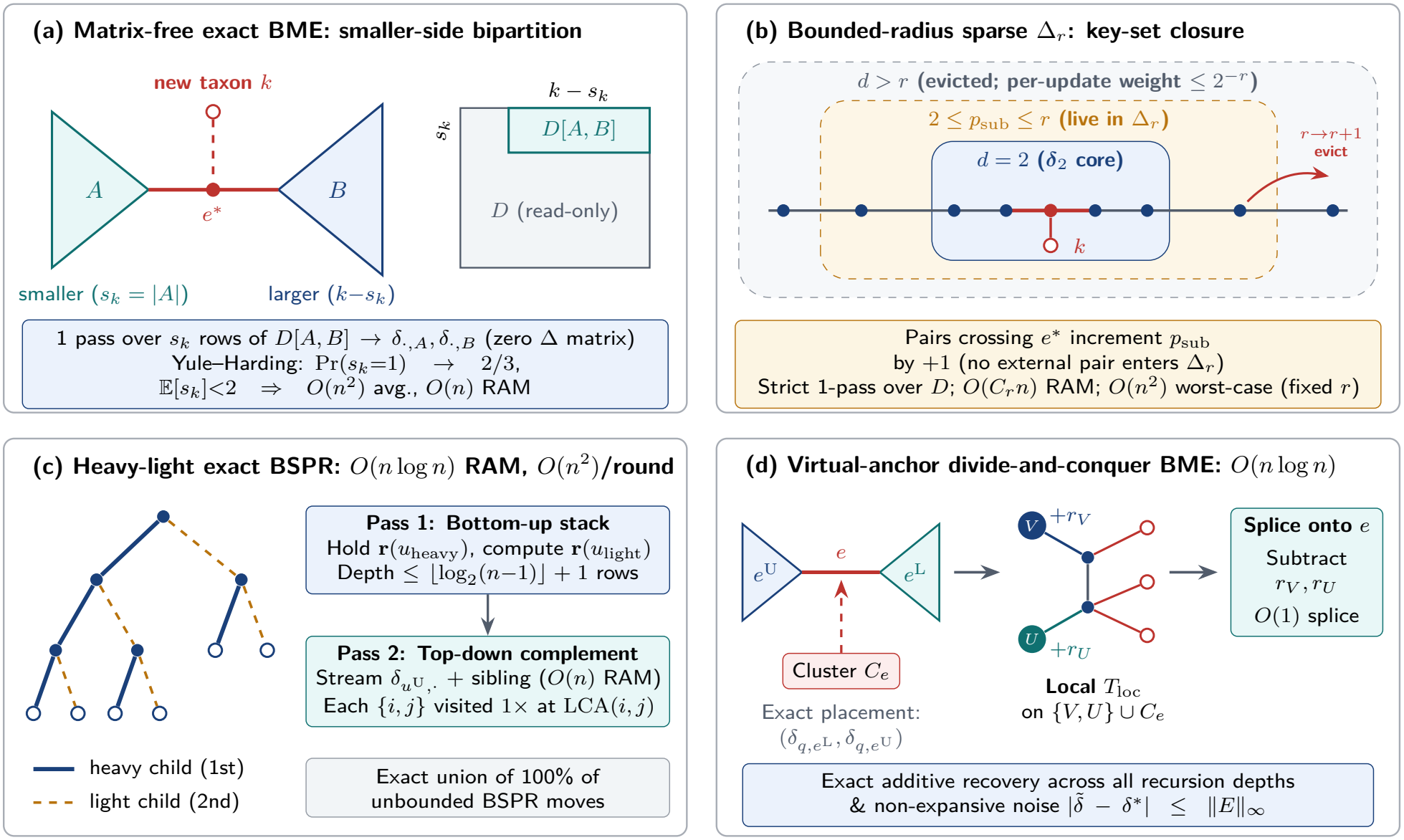
Core mathematical mechanics of the linear-space BME algorithms. **(a)** *Matrix-free exact BME* (Section 3.2): inserting taxon *k* on *e*^*^ partitions *T*_*k*_ into smaller side *A* (*s*_*k*_ = |*A*|) and larger side *B*; updating every affected entry of ***δ***_2_ requires only one cross-block pass over *D*[*A, B*], with *s*_*k*_ = 1 occurring with probability 2*/*3 on Yule–Harding trees. **(b)** *Bounded-radius sparse BME* (Section 3.3): inserting *k* strictly increments *p*_sub_ across *e*^*^ by +1, guaranteeing monotonic key-set closure of Δ_*r*_ in a single streaming pass over *D* with *O*(*C*_*r*_*n*) RAM and per-update weight ≤ 2^−*r*^ for omitted distant insertions. **(c)** *Heavy-light exact BSPR* (Section 4.2): recursing into the heavy child first bounds active bottom-up row buffers to ≤ ⌊log_2_(*n* − 1)⌋ + 1 in Pass 1, while Pass 2 streams upper complements top-down (covering both upper-complement prunes and sibling-clade regrafts), visiting each leaf pair once at its lowest common ancestor. **(d)** *Virtual-anchor divide-and-conquer BME* (Section 5.3): queries placed onto backbone branch *e* form a local subproblem augmented with virtual anchors *V* = *e*^U^ and *U* = *e*^L^ using already-computed placement distances; subtracting exact subtree radii (*r*_*V*_, *r*_*U*_ ) splices *T*_loc_ directly onto *e* with exact additive recovery and non-expansive noise propagation.

#### Expected time complexity on phylogenetic trees

At iteration *k*, Steps 1, 2, and 4 each require *O*(*k*) time, whereas Step 3 takes *O*(*s*_*k*_ · *k*) time (reading *s*_*k*_ rows of *D*). How large is *s*_*k*_ on typical phylogenetic trees?

Consider the standard **Yule–Harding** speciation model (where each extant lineage splits at an equal rate, producing a representative distribution of moderately balanced phylogenetic trees;Aldous, 1996). A classical combinatorial result (McKenzie and Steel, 2000) shows that a random Yule–Harding tree on *k* + 1 leaves contains (*k* + 1)*/*3 expected cherries (pairs of sibling leaves), meaning that 2*/*3 of all leaves sit on cherry edges. Under random taxon insertion order (when the intermediate reconstructed trees *T*_*k*+1_ follow the sampling-consistent Yule–Harding distribution, as on additive or topologically consistent distances), the last-inserted taxon *k* is exchangeable with all *k* + 1 leaves, so the probability that it lands on an external branch (*s*_*k*_ = 1) converges to 2*/*3, and the expected smaller-side size satisfies E[*s*_*k*_] ≤ 2 − 3*/*(*k* + 1) < 2 = *O*(1) (proof in Supplementary Note S3). Even under Aldous’s *β* = −1 splitting model—a standard family of strongly skewed random trees capturing the deeper imbalance often observed in empirical phylogenies (Aldous, 1996)—we prove E[*s*_*k*_] = Θ(log *k*) (Supplementary Note S3), a full log *n* factor faster than classical Δ-based BME’s *O*(*n*^2^ log^2^ *n*) scaling under *β* = −1.

##### Theorem 2

(Matrix-Free Exact BME Equivalence and Complexity). *For any symmetric n* × *n matrix D with finite entries (requiring neither metricity nor non-negativity), matrix-free exact BME produces the exact same tree topology and Pauplin balanced branch lengths as Desper and Gascuel (2002) in exact arithmetic, using strictly O*(*n*) *working memory (excluding D). Under random taxon insertion order, when intermediate reconstructed topologies follow the corresponding random tree model (e*.*g*., *on additive or topologically consistent distances):*

1. *On Yule–Harding trees (β* = 0), Pr(*s*_*k*_ = 1) → 2*/*3 *and* E[*s*_*k*_] < 2, *yielding O*(*n*^2^) ***expected total time*** *(improving upon Desper and Gascuel’s O*(*n*^2^ log *n*)).
2. *On Aldous β* = −1 *trees*, E[*s*_*k*_] = *O*(log *k*), *yielding O*(*n*^2^ log *n*) *expected total time (improving upon O*(*n*^2^ log^2^ *n*)).
3. *In the adversarial comb-tree worst case, total time is O*(*n*^3^).

### 3.3 Bounded-Radius Sparse BME: Single-Pass Streaming Companion

Although matrix-free exact BME is fast whenever rows of *D* are cheap to read, Eq. (13) evaluates each pair (*i, j*) roughly (1 + E[*s*_*k*_]) ≈ 4–5× on empirical trees. When individual distance evaluations are expensive (e.g., wide sequence alignments with *L >* 10,000 sites) or distances arrive sequentially from a compressed lower-triangular file on disk, evaluating every pairwise distance *strictly once* is highly advantageous.

As Tapo and Zhu (2026) observed, updates in Eq. (7) carry a weight 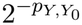 that vanishes exponentially with topological distance from the insertion branch. Merely skipping distant updates inside a dense Δ matrix, however, would still incur *O*(*n*^2^) memory. We resolve both time and memory simultaneously by replacing Δ with a **bounded-radius sparse table** Δ_*r*_ (for a fixed integer radius *r* ≥ 2), storing *δ*_*X,Y*_ *only* for disjoint subtree pairs {*X, Y* } whose topological subtree distance *p*_sub_(*X, Y* ) (number of edges separating their root vertices) satisfies

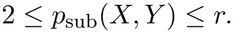

Here ***δ***_2_ forms the exact *r* = 2 base layer, while Δ_*r*_ generalizes it to arbitrary radius *r*.

#### Monotonic key-set closure and bounded-radius truncation

A simple topological property makes Δ_*r*_ completely self-contained in a single pass over *D* (Figure 2b): *inserting a new taxon never decreases the topological distance between any two existing subtrees*. Pairs straddling the insertion branch *e*^*^ have their subtree distance incremented by 1; pairs transitioning from distance *r* to *r* + 1 are evicted from Δ_*r*_, and no previously evicted pair can ever re-enter Δ_*r*_. Moreover, every newly formed pair involving the insertion link node *l* or leaf *k* within distance *r* is initialized in *O*(1) per pair solely from ***δ***^(*k*)^ and pre-insertion entries already resident in Δ_*r*_. For an affected existing pair (*X, Y* ) at distance *d* = *p*_sub_(*X, Y* ) ≤ *r* (where *k* enters subtree *Y* at post-insertion distance 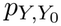 ), the far-side lookup pair (*X, Y*_0_) lies at pre-insertion distance 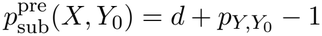: whenever 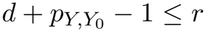 (i.e., 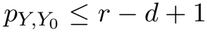), 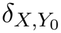 resides in Δ_*r*_ and the Step 3 update in Eq. (7) is applied directly; updates with 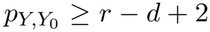 are omitted, avoiding any lookup beyond Δ_*r*_ or re-reads of *D*.

#### Why memory scales as *O*(*C*_*r*_*n*) **rather than** *O*(*rn*)

On a binary tree, the number of disjoint subtrees within topological distance *r* of a given node depends only on *r* and local tree balance—not on *n*. In the worst case of a locally complete binary neighborhood, a ball of radius *r* contains *O*(2^*r*^) subtrees; on Yule–Harding trees, the expected number of live entries per taxon *C*_*r*_ grows asymptotically as Θ(2^*r/*2^) and remains strictly independent of *n* (for example, yielding 0.87 GiB total peak RSS at *r* = 10 and 1.63 GiB at *r* = 12 on *n* = 100,000 simulated Yule–Harding trees; Table 4). Thus, for any fixed constant radius *r*, working memory is strictly *O*(*n*), while writing *O*(*C*_*r*_*n*) makes the dependence on *r* explicit.

##### Theorem 3

(Bounded-Radius Sparse BME Properties). *For any integer radius r* ≥ 2:

1. ***Strict single pass:*** *Bounded-radius sparse BME reads each prefix row d*_*k*,0_, …, *d*_*k,k*−1_ *exactly once during Step 1 and performs zero reads of D in Step 3*.
2. ***Exact key-set closure and exact limit:*** *At every iteration k, Δ*_*r*_ *maintains the exact set of disjoint subtree pairs with* 2 ≤ *p*_sub_(*X, Y* ) ≤ *r. Whenever r* ≥ *n* − 1, *no pair is evicted or truncated and bounded-radius sparse BME is algebraically identical to exact Desper–Gascuel BME*.
3. ***Per-update exponential attenuation and residual-diameter bound:*** *For finite r, every omitted Step 3 update to an entry at distance d* ≤ *r originates at distance* 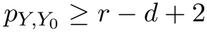 *and therefore carries per-update error at most* 2^−(*r*−*d*+2)^diam(*D*) *(at most* 2^−*r*^diam(*D*) *in the* ***δ***_2_ *layer d* = 2*). Cumulatively across all n insertions, once the depth-*(*r* − 1) *backbone of subtree Y is established, any* ***δ***_2_ *entry* 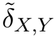 *freezes at an early-taxon weighted average across its depth-*(*r* − 1) *residual subclades* {*Z*_*j*_}, *whose total error is bounded by their weighted residual diameter Σ*_*j*_ *w*_*Y*_ (*Z*_*j*_) diam(*Z*_*j*_) *(Supplementary Note S4)*.
4. ***Worst-case quadratic time and linear space:*** *Working memory is O*(*C*_*r*_*n*) *(O*(*n*) *for any fixed r, since C*_*r*_ ≤ *O*(2^*r*^)*), and total time is O*(*n*^2^ + *r* 2^*r*^*n*) = *O*(*n*^2^) *for any fixed r even in the worst case*.

## 4. Linear- and Near-Linear-Space Exact Tree Refinement: BNNI and BSPR

In practical phylogenetics, *de novo* tree construction is routinely followed by topological refinement via Nearest Neighbor Interchange (BNNI) and Subtree Pruning and Regrafting (BSPR) (Desper and Gascuel, 2002; Hordijk and Gascuel, 2005; Lefort et al., 2015). Until now, exact BNNI and BSPR required materializing and updating the *O*(*n*^2^) matrix Δ, meaning that even if initial tree construction ran in *O*(*n*) memory, invoking refinement immediately re-hit the quadratic memory wall. Here we eliminate Δ from both refinement algorithms.

### 4.1 Matrix-Free Exact BNNI (*O*(*n*) Working Memory)

Consider an internal branch *e* = (*u, v*) separating four incident subtrees (*A, B*) at *u* and (*C, D*) at *v*. Under BME, the exact balanced tree-length change produced by swapping *B* ↔ *C* (or *B* ↔ *D*) depends solely on the six pairwise balanced average distances among {*A, B, C, D*} (Desper and Gascuel, 2002):

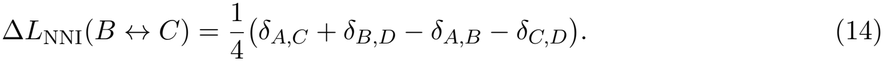

Notice the topological separations of these six pairs: (*A, B*) and (*C, D*) are **distant-2** pairs (already stored in ***δ***_2_), whereas (*A, C*), (*A, D*), (*B, C*), (*B, D*) are **distant-3** corner pairs separated by the single internal branch *e*.

Consequently, evaluating *every* candidate NNI swap across the entire tree requires storing only two *O*(*n*) structures:

- ***δ***_2_ (2*N* values): all distant-2 subtree pairs; and
- ***δ***_3_ (4*N* values): the four distant-3 corner distances around each internal branch, totaling 6*N* scalar values (under 10 MB in double precision at *n* = 100,000) with zero Δ matrix.

#### Exact matrix-free BNNI update

When a swap *B* ↔ *C* is applied across branch *e*, the entries of ***δ***_2_ and ***δ***_3_ that change are strictly those whose connecting paths traverse the swapped region: subtrees inside *A* ∪ *D* experience a balanced weight exchange between *B* and *C*, whereas subtrees inside *B* ∪ *C* experience a symmetric exchange between *A* and *D*. Directly paralleling Step 3 of matrix-free exact BME (Section 3.2), we select the smaller side *S* = arg min{|*B* ∪ *C*|, |*A* ∪ *D*|}, perform a single pass over the cross-block *D*[*S, T* \ *S*] to compute all four cross-boundary balanced leaf vectors simultaneously—*δ*_·,*B*_ and *δ*_·,*C*_ on *A* ∪ *D* together with *δ*_·,*A*_ and *δ*_·,*D*_ on *B* ∪ *C*—propagate them bottom-up in *O*(*n*) time, and update all five affected local and distant-2/distant-3 regions in *O*(*n*) time (Supplementary Note S5). In steepest-descent mode (applying the single globally best swap per step), this yields topologies and branch lengths mathematically identical to Desper and Gascuel (2002) and FastME 2.0.

### 4.2 Heavy-Light Exact BSPR (*O*(*n* log *n*) Working Memory, *O*(*n*^2^) Time/Round)

Subtree Pruning and Regrafting (SPR) explores a substantially larger neighborhood than NNI— *O*(*n*^2^) candidate moves per round—and frequently achieves markedly shorter and more accurate trees (Lefort et al., 2015). Under Hordijk and Gascuel (2005) (Eq. 5) and FastME 2.0, evaluating all *O*(*n*) candidate regraft branches for a single pruned subtree *W*_*p*_ (with original sibling *W*_0_) traverses the remaining tree in *O*(*n*) time, but requires the complete distance vectors 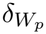 and 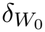 to every subtree in *T* . Classical implementations precompute all *N* rows simultaneously inside the *O*(*n*^2^) matrix Δ.

To evaluate *all O*(*n*^2^) exact unbounded BSPR moves in *O*(*n*^2^) time per round *without storing* Δ, we combine an optimal expression-tree register-scheduling rule (Sethi and Ullman, 1970) with a two-pass tree decomposition (Figure 2c):

#### Pass 1: Heavy-light bottom-up sweep (*O*(*n* log *n*) space, *O*(*n*^2^) time)

Every lower-subtree distance vector 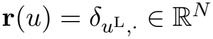 satisfies the linear recurrence 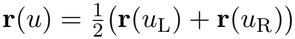 from its left and right children *u*_L_, *u*_R_. Instead of storing all *N* rows simultaneously, we execute a postorder traversal that **always recurses into the larger (heavy) child first**, keeping its completed vector **r**(*u*_heavy_) on a stack while computing the smaller (light) child **r**(*u*_light_). Once both children complete, we evaluate all *upward* SPR moves pruning 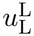 or 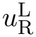 and regrafting outside *u*^L^ (i.e., into the complement *u*^U^, where *W*_0_ is the sibling child and both **r**(*u*_L_) and **r**(*u*_R_) are live), merge them into **r**(*u*), and immediately release both child buffers.

Because the stack depth increments only when descending into a *light* child (whose leaf count is at most half that of its parent), the peak number of simultaneously active row buffers satisfies

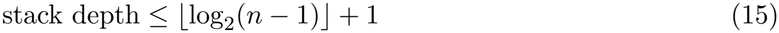

for *any* binary tree topology, including maximally unbalanced caterpillar (comb) trees (where every light child is a single leaf and stack depth is only 2; proof in Supplementary Note S5). Every leaf row of *D* is read strictly once during Pass 1, yielding *O*(*n*^2^) time and strictly *O*(*n* log *n*) working memory.

#### Pass 2: Preorder top-down complement streaming (*O*(*n*) space, *O*(*n*^2^) time)

Pass 1 evaluates all SPR moves pruning a lower clade 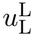 (or 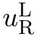 ) and regrafting above its parent *u* (into *u*^U^). The remaining exact BSPR moves fall into two classes at each internal node *u*: (i) pruning the *upper* complement *u*^U^ (including the root leaf 0^U^ = {0} at *u* = 0) and regrafting inside 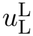 or 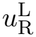 ; and (ii) pruning a child clade 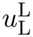 and regrafting strictly inside its *sibling* clade 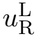 (and symmetrically 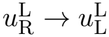).

Both classes require exactly two vectors restricted to *u*^L^: the parent complement vector 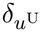 (streamed top-down in preorder in a single global length-*N* array) and the cross-child vectors 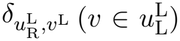) and 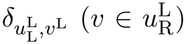, computed from the cross-child block 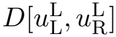 in a second global length-*N* array. Once both classes are evaluated at *u*, the complement vector updates in place for the two disjoint children via

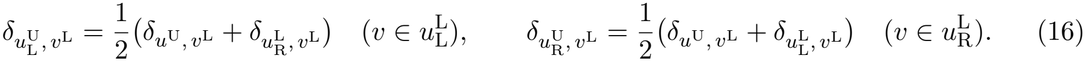

Because every unordered pair of leaves {*i, j*} has a unique lowest common ancestor *u* = LCA(*i, j*), summing the cross-child evaluations across all internal nodes *u* visits each of the 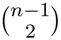 non-root pairwise distances *strictly once*. Consequently, Pass 2 evaluates all remaining BSPR moves in *O*(*n*^2^) time and *O*(*n*) sequential working memory (full move-set completeness and complexity proof in Supplementary Note S5).

##### Theorem 4

(Heavy-Light Exact BSPR). *The two-pass heavy-light BSPR algorithm evaluates the exact union of all valid unbounded BSPR moves of Hordijk and Gascuel (2005) and FastME 2*.*0 in O*(*n*^2^) *time per round and O*(*n* log *n*) *sequential working memory (zero* Δ *matrix), matching FastME 2*.*0 identically in steepest-descent mode*.

### 4.3 Bounded-Radius Search and Collision-Free Simultaneous Batching

Two orthogonal algorithmic accelerations make BNNI and BSPR practical on trees with tens to hundreds of thousands of taxa:

1. **Bounded-radius regraft search (***r*_max_): Following Hordijk and Gascuel (2005), restricting candidate regraft positions to topological distance ≤ *r*_max_ from the prune edge (typically *r*_max_ = 8–10) prunes distant regrafts that rarely improve *L*(*T* ). When handed a prebuilt Δ_*r*_ table with *r* ≥ *r*_max_ + 2 from bounded-radius sparse BME (Section 3.3; supported in bmel’s internal BSPR engine via `delta_r_init`), Round 1 evaluates the entire bounded-radius neighborhood directly on Δ_*r*_ in *O*(*C*_*r*_*n*) time with zero reads of *D*. Because SPR regrafting shortens topological distances near the regraft site (so Δ_*r*_ is not closed after moves are applied), subsequent rounds transition seamlessly to the heavy-light search engine capped at distance *r*_max_ (*O*(*n* log *n*) working RAM and *O*(*n*^2^) time per round, with far smaller tree-traversal overhead than unbounded search).
2. **Collision-free simultaneous batch rounds:** Classical steepest-descent NNI and BSPR apply only the single best move per round, requiring thousands of *O*(*n*^2^) rounds on large trees. Extending the simultaneous-move strategy of Guindon and Gascuel (2003), we greedily select a maximal set of mutually vertex-disjoint improving moves (locking the 1-hop neighborhood of each internal branch for BNNI, and the full prune-to-regraft path plus 1-hop endpoints for BSPR) and apply them together in one round. Because simultaneous disjoint moves can occasionally interact weakly through distant Pauplin weights, every batched round is verified by an exact global evaluation of *L*(*T* ): if the batch fails to strictly decrease *L*(*T* ), the batch is cleanly rolled back and the single top-ranked move is applied instead. This guarantees strict monotonic descent in *L*(*T* ) while reducing large-tree SPR convergence from thousands of rounds to roughly 10–40 rounds.

## 5 Unified Matrix-Free BME Workflows

Eliminating Δ removes the internal working-memory wall, while every algorithm in Sections 3 and 4 accesses *D* strictly *read-only*—querying only prefix rows *d*_*k*,0…*k*−1_ and cross-blocks *D*[*A, B*]. Consequently, *D* itself never needs to be materialized in memory or on disk: pairwise distances can be supplied on demand from raw sequence alignments, genome sketches, or continuous feature embeddings via a lazy distance interface (detailed in Section 8). Crucially, the exact same *O*(*n*) distant-2 invariant ***δ***_2_ immediately unifies three major downstream phylogenetic workflows within one coherent mathematical framework.

### 5.1 Exact Fixed-Backbone Phylogenetic Placement

Inserting newly observed taxa—such as amplicon sequence variants, viral genomes, or metagenome-assembled genomes—onto an established reference phylogeny is a foundational task in microbiome research and genomic epidemiology (Matsen et al., 2012; Balaban et al., 2022). Under matrix-free BME, *exact fixed-backbone phylogenetic placement is simply Step 1 and Step 2 of taxon addition without modifying the reference tree*.

Given a fixed binary backbone tree *T*_*B*_ on *B* taxa, we compute its exact ***δ***_2_ vectors once in *O*(*B*^2^) time and *O*(*B*) working memory. Each query taxon *q* ∈ {1, …, *Q*} is then evaluated independently in *O*(*B*) time via one bottom-up 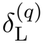 pass and one top-down 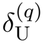 plus Eq. (9) scan, returning:

- the globally optimal attachment branch *e*^*^ = arg min_*e*_ Δ*L*(*q, e*),
- the exact balanced pendant branch length 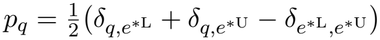, and
- the exact distal attachment position along *e*^*^.

Because queries stream independently against the fixed backbone, total placement complexity is *O*(*QB*) time (plus *O*(*B*^2^) backbone preprocessing if ***δ***_2_ is not precomputed) and *O*(*B*) working memory (with zero *B* × *B* or *Q* × *B* matrix stored in RAM, and only *O*(*BL*) sequence memory for alignments).

### 5.2 Exact BME Tree-Fusing for Taxon-Order Robustness

Unlike agglomerative NJ, which produces a single deterministic topology (up to ties), greedy taxon-addition BME depends on the order in which taxa are inserted. While order dependence can be seen as a sensitivity, it also confers an exploration advantage familiar from multi-start ML search and *k*-means clustering: evaluating *K* independent random taxon orderings samples distinct basins of the BMEP objective landscape.

To recombine superior subtrees across *K* candidate topologies *T*_1_, …, *T*_*K*_, we adapt tree-fusing (Goloboff, 1999) from maximum parsimony to BME. For any rooted clade *A* (with root *a* ≥ 1 and left child *L*) inside a binary tree *T* = *A* ∪ *R*_out_, substituting the ***δ***_2_-only branch length formulas (Eqs. 10–11) into the sum of branch lengths strictly inside *A* causes every outgroup term 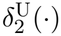 to telescope out identically, leaving the exact internal Pauplin length of *A* (where *p*_*i,j*_(*A*) = *p*_*i,j*_(*T* ) retains the degree-2 clade root vertex *a*) in *O*(*n*) total time across all clades (proof in Supplementary Note S6):

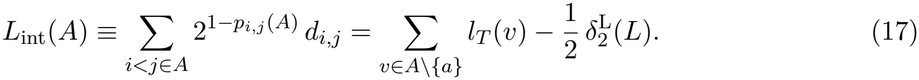

Shared clades across *T*_1_, …, *T*_*K*_ can be identified in *O*(*Kn*) time, donor clades with strictly lower *L*_int_(*A*) screened, and maximal vertex-disjoint improving sets spliced into the recipient topology.

One mathematical subtlety distinguishes BME tree-fusing from parsimony fusing: across any clade *A* with complement *R*_out_ (both retaining their boundary root vertices), total balanced tree length decomposes exactly as

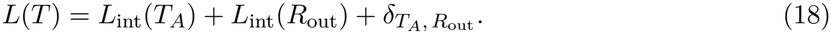

Because altering *T*_*A*_ modifies the balanced leaf weights *w*_*A*_(*i*) at the root of *A*, it also perturbs the cross-term 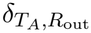 . Accordingly, *L*_int_(*A*) serves as a fast *O*(*n*) screening criterion, and every fused candidate is verified by an exact global evaluation of *L*(*T* ), strictly guaranteeing *L*(*T*_fused_) ≤ min_*k*_ *L*(*T*_*k*_). We present BME tree-fusing concisely here as a clean algebraic corollary of ***δ***_2_ and defer a broader investigation of multi-start BME heuristics to future work.

### 5.3 Recursive Virtual-Anchor Divide-and-Conquer BME

To push scalability beyond *O*(*n*^2^) into the multi-million-taxon regime, divide-and-conquer frameworks partition taxa around a backbone tree and solve smaller subproblems (Roshan et al., 2004; Balaban et al., 2022, 2024; Walia et al., 2026). Like DIPPER (Walia et al., 2026), our approach uses hard-partition placement onto backbone branches to achieve *O*(*n* log *n*) time and *O*(*n*) space; under BME, however, exact placement (Section 5.1) and Pauplin’s balanced weights enable an unusually clean virtual-anchor formulation that eliminates both heuristic *K*-closest tip selection and separate supertree-merging heuristics.

**Algorithm**. Given a maximum subproblem size *B* (e.g., 5,000–10,000; Figure 2d):

1. **Backbone construction:** Select *B* backbone taxa via deterministic evenly spaced integer striding across the input (avoiding both random-number-generator dependence in default mode and single-clade collapse on taxonomically sorted datasets; at recursion depths ≥ 1, the two inherited virtual anchors *V, U* are always pinned into the local backbone so no subproblem ever accumulates more than two virtual anchors) and reconstruct a backbone tree *T*_*B*_ via matrix-free exact BME (optionally refined with BNNI/BSPR).
2. **Exact placement and partitioning:** Place all *Q* = *n* − *B* remaining queries onto *T*_*B*_ (Section 5.1) in *O*(*QB*) time, partitioning queries by their optimal backbone branch *e* into disjoint clusters *C*_*e*_.
3. **Virtual-anchor subproblem augmentation:** For each non-empty cluster *C*_*e*_, augment *C*_*e*_ with two **virtual anchor taxa** representing the two complementary backbone subtrees separated by branch *e*: *V* = *e*^U^ and *U* = *e*^L^. Every distance involving *V* and *U* is already available at zero additional cost from Step 2 and backbone ***δ***_2_:

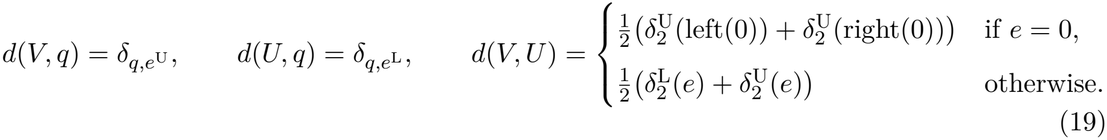
4. **Recursive reconstruction and exact radial splicing:** Reconstruct a local binary tree *T*_loc_ on {*V, U* } ∪ *C*_*e*_, recursing whenever |*C*_*e*_| + 2 *> B* (computing virtual-anchor distances on the fly to preserve strictly *O*(*n*) working memory). Define the exact backbone subtree radii at the two endpoints of branch *e*:

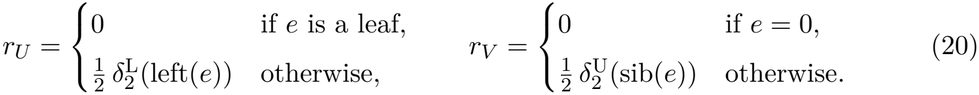

Subtract *r*_*V*_ and *r*_*U*_ from the terminal branch lengths incident to *V* and *U* in *T*_loc_, and splice

*T*_loc_ directly onto backbone branch *e* in *O*(1) operations.

#### Theorem 5

(Exact Additive Recovery and Non-Expansive Noise of Virtual-Anchor Divide-and–Conquer BME). *For any recursion depth d* ≥ 1:

1. ***Exact additive recovery:*** *If D is an additive tree metric on an unrooted binary tree T* ^*^, *then virtual-anchor divide-and-conquer BME recovers both the exact topology and all* 2*n* − 3 *exact branch lengths of T* ^*^ *across arbitrary recursion depths*.
2. ***Non-expansive noise propagation:*** *For any noisy dissimilarity matrix D* = *D*^*^ + *E, because every virtual anchor averages distances using positive Pauplin weights summing to* 1 *(a convex combination), every induced anchor distance satisfies* 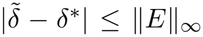 *at every recursion depth (where δ*^*^ *denotes the noiseless balanced distance on the same anchor topology); additive estimation noise never amplifies with recursion depth*.
3. ***Complexity:*** *Under balanced partitioning with fixed constant B, virtual-anchor divide-and-conquer BME runs in O*(*nB* log_*B*_ *n*) = *O*(*n* log *n*) *time (and Õ*(*n*) *time for polylogarithmic B) and strictly O*(*n*) *working memory*.

The full proof of Theorem 5 is given in Supplementary Note S7. Because both DIPPER and virtual-anchor divide-and-conquer BME share the same *O*(*n* log *n*) hard-partition divide-and-conquer skeleton, head-to-head empirical benchmarks (planned alongside our empirical biological evaluation in Section 7) can directly isolate the impact of exact BME placement and reconstruction against heuristic NJ-based divide-and-conquer.

## 6 Results

### 6.1 Unified Asymptotic Complexity Comparison

Table 2 compares the asymptotic working memory, total end-to-end memory from a multiple sequence alignment of width *L*, and computational time complexity of our matrix-free BME pipeline against classical Δ-based implementations (FastME 2.0 and `scikit-bio`). Across every stage of the pipeline, we collapse working memory from *O*(*n*^2^) to *O*(*n*) (or *O*(*n* log *n*) for unbounded exact BSPR), eliminate the *O*(*n*^2^) input matrix via on-the-fly distance evaluation, reduce exact taxon-addition BME average-case time from *O*(*n*^2^ log *n*) to *O*(*n*^2^), and extend seamlessly to *O*(*n* log *n*) divide-and-conquer.

**Table 2:**
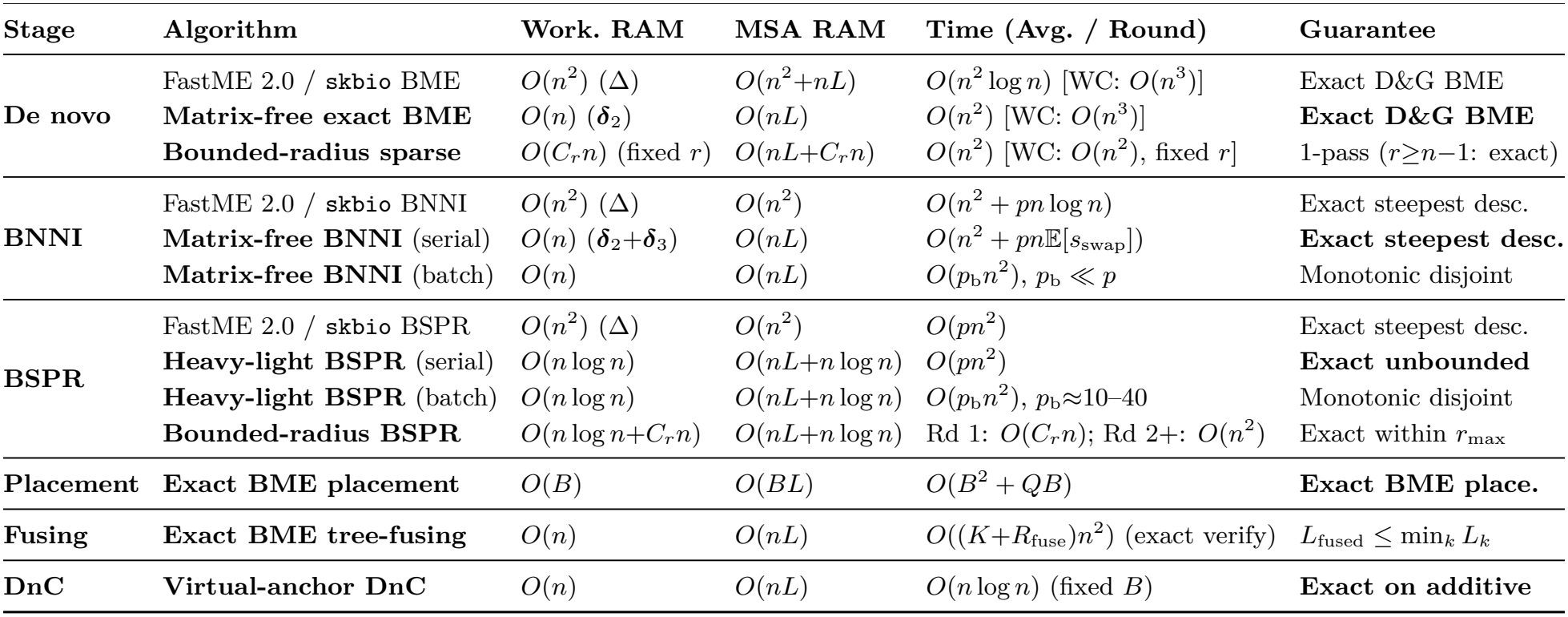
Asymptotic space and time complexity of our unified BME framework versus classical Δ-based implementations (FastME 2.0 and `scikit-bio`). Here *n* is the number of taxa, *L* is alignment width, *p* is the number of serial NNI/SPR steps (*p*_b_ ≪ *p* for simultaneous batched rounds), E[*s*_swap_] is the expected smaller-side size across a swapped internal branch (Θ(log *n*) on a uniformly random internal edge of a Yule–Harding tree, distinct from taxon-addition E[*s*_*k*_] < 2), *r* is the sparse Δ_*r*_ radius (*C*_*r*_ mean live entries per taxon; *O*(1) for fixed *r*), *r*_max_ is the bounded-radius BSPR regraft cap, *B* is backbone size, *Q* is query count, and *K* is the number of candidate trees in tree-fusing (with *R*_fuse_ verification rounds). Time bounds report distance-oracle queries and arithmetic operations (multiply distance-query terms by per-pair evaluation cost *f* (*L*) when computed on the fly from an alignment of width *L*, or *O*(1) on a precomputed matrix). Average-case bounds assume Yule–Harding trees under random taxon order; WC denotes worst case.

| **Stage** | **Algorithm** | **Work. RAM** | **MSA RAM** | **Time (Avg. / Round)** | **Guarantee** |
|---|---|---|---|---|---|
| **De novo** | FastME 2.0 / skbio BME | *O*(*n*<sup>2</sup>) (Δ) | *O*(*n*<sup>2</sup>+*nL*) | *O*(*n*<sup>2</sup> log *n*) [WC: *O*(*n*<sup>3</sup>)] | Exact D&G BME |
|  | **Matrix-free exact BME** | *O*(*n*) (***δ***<sub>2</sub>) | *O*(*nL*) | *O*(*n*<sup>2</sup>) [WC: *O*(*n*<sup>3</sup>)] | **Exact D&G BME** |
|  | **Bounded-radius sparse** | *O*(*C*<sub>*r*</sub>*n*) (fixed *r*) | *O*(*nL*+*C*<sub>*r*</sub>*n*) | *O*(*n*<sup>2</sup>) [WC: *O*(*n*<sup>2</sup>), fixed *r*] | 1-pass (*r*≥*n*−1: exact) |
| **BNNI** | FastME 2.0 / skbio BNNI | *O*(*n*<sup>2</sup>) (Δ) | *O*(*n*<sup>2</sup>) | *O*(*n*<sup>2</sup> + *pn* log *n*) | Exact steepest desc. |
|  | **Matrix-free BNNI** (serial) | *O*(*n*) (***δ***<sub>2</sub>+***δ***<sub>3</sub>) | *O*(*nL*) | *O*(*n*<sup>2</sup> + *pn*𝔼[*s*<sub>swap</sub>]) | **Exact steepest desc.** |
|  | **Matrix-free BNNI** (batch) | *O*(*n*) | *O*(*nL*) | *O*(*p*<sub>b</sub>*n*<sup>2</sup>), *p*<sub>b</sub> ≪ *p* | Monotonic disjoint |
| **BSPR** | FastME 2.0 / skbio BSPR | *O*(*n*<sup>2</sup>) (Δ) | *O*(*n*<sup>2</sup>) | *O*(*pn*<sup>2</sup>) | Exact steepest desc. |
|  | **Heavy-light BSPR** (serial) | *O*(*n* log *n*) | *O*(*nL*+*n* log *n*) | *O*(*pn*<sup>2</sup>) | **Exact unbounded** |
|  | **Heavy-light BSPR** (batch) | *O*(*n* log *n*) | *O*(*nL*+*n* log *n*) | *O*(*p*<sub>b</sub>*n*<sup>2</sup>), *p*<sub>b</sub>≈10–40 | Monotonic disjoint |
|  | **Bounded-radius BSPR** | *O*(*n* log *n*+*C*<sub>*r*</sub>*n*) | *O*(*nL*+*n* log *n*) | Rd 1: *O*(*C*<sub>*r*</sub>*n*); Rd 2+: *O*(*n*<sup>2</sup>) | Exact within *r*<sub>max</sub> |
| **Placement** | **Exact BME placement** | *O*(*B*) | *O*(*BL*) | *O*(*B*<sup>2</sup> + *QB*) | **Exact BME place.** |
| **Fusing** | **Exact BME tree-fusing** | *O*(*n*) | *O*(*nL*) | *O*((*K*+*R*<sub>fuse</sub>)*n*<sup>2</sup>) (exact verify) | *L*<sub>fused</sub> ≤ min<sub>*k*</sub> *L*<sub>*k*</sub> |
| **DnC** | **Virtual-anchor DnC** | *O*(*n*) | *O*(*nL*) | *O*(*n* log *n*) (fixed *B*) | **Exact on additive** |

### 6.2 Scalability, Exactness, and Memory Efficiency up to Ten Million Taxa

We first benchmarked tree reconstruction speed, process-isolated peak memory (RSS), and numerical exactness across simulated 2,000-bp Jukes–Cantor DNA alignments spanning five orders of magnitude (*n* = 1,000 to 10,000,000 taxa; Section 8.3) on a single 16-core Zen 5 workstation (123 GiB RAM). To separate algorithmic gains from file-parsing overhead, we evaluated both an in-memory API benchmark (passing an identical precomputed distance matrix *D* to `scikit-bio` and `bmel`) and end-to-end reconstruction from PHYLIP matrices (including FastME 2.0) and compressed FASTA alignments (on-the-fly matrix-free `bmel` and VeryFastTree).

Figure 3 and Table 3 establish three core scalability findings across *n* = 1,000–50,000:

1. **Exact topological equivalence across every exact BME engine:** At every scale from *n* = 1,000 to 50,000, matrix-free exact BME—whether fed a precomputed dense matrix, a PHYLIP file, or raw compressed FASTA on the fly—reproduces the exact topology and global Pauplin length *L*(*T* ) of both `scikit-bio` (`float64`) and FastME 2.0 (nRF = 0.0000 at every tested size).
2. **Eliminating** Δ **alone yields** 15.3× **speedup and** 3.0× **RAM reduction:** On identical precomputed double-precision matrices at *n* = 50,000, removing the *O*(*n*^2^) matrix Δ reduces peak RSS from 56.0 GiB (`scikit-bio float64`) to 18.7 GiB (bmel dense *D*), and cuts compute time 15.3× from 193.6 s to 12.6 s (8.2× faster than even single-precision `scikit-bio` BME at 103.1 s and 28.1 GiB). Against FastME 2.0 (PHYLIP input, whose 68.3 s measurement reflects end-to-end process wall time including ASCII matrix parsing) at *n* = 10,000, bmel cuts end-to-end PHYLIP runtime 10.7× (6.38 s total vs. 68.3 s; compute-only 0.78 s) and peak RSS 7.4× (800 MiB vs. 5.78 GiB).
3. **Eliminating** *D* **yields a** 583× **memory reduction while still beating in-memory** `scikit-bio` **by** 11.7×: Computing all 1.25 × 10^9^ Jukes–Cantor pairwise distances on the fly from compressed FASTA at *n* = 50,000, matrix-free exact BME completes in 16.6 s compute (17.4 s end-to-end) and 98.5 MiB peak RSS—11.7× faster and 583× less memory than in-memory double-precision `scikit-bio` BME (292× less memory than single-precision `scikit-bio`), with nRF = 0.0000. Bounded-radius sparse BME (*r* = 10) further accelerates 50,000-taxon reconstruction to 9.91 s (19.5× faster than `scikit-bio`) in 466 MiB RAM.

**Table 3:**
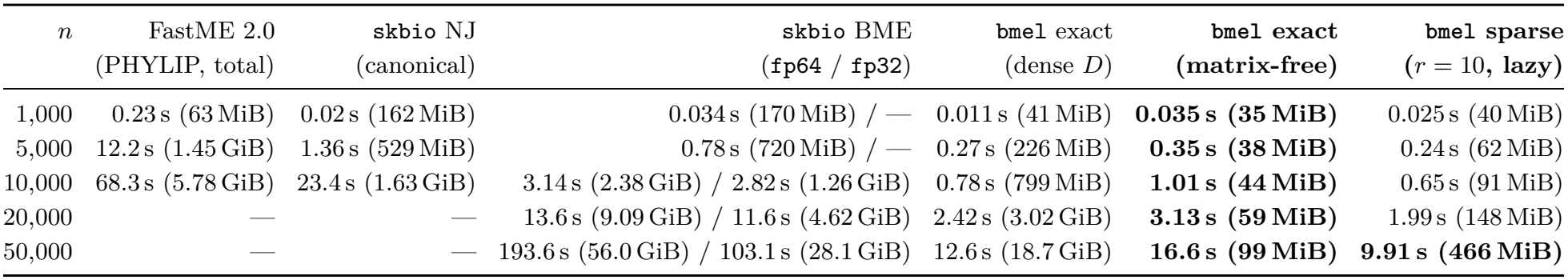
Process-isolated tree reconstruction time and peak RSS (16 Zen 5 cores, 2,000-bp JC DNA) comparing FastME 2.0 (end-to-end PHYLIP wall time including ASCII parsing), `scikit-bio` main (`bf6c552`, in-memory compute time), and `bmel` v0.4.0 (commit `c6e7dae`, compute time for dense *D* vs. on-the-fly matrix-free from `.fa.gz`). All exact BME methods achieve nRF = 0.0000 relative to `scikit-bio float64` BME at every size.

**Figure 3:**
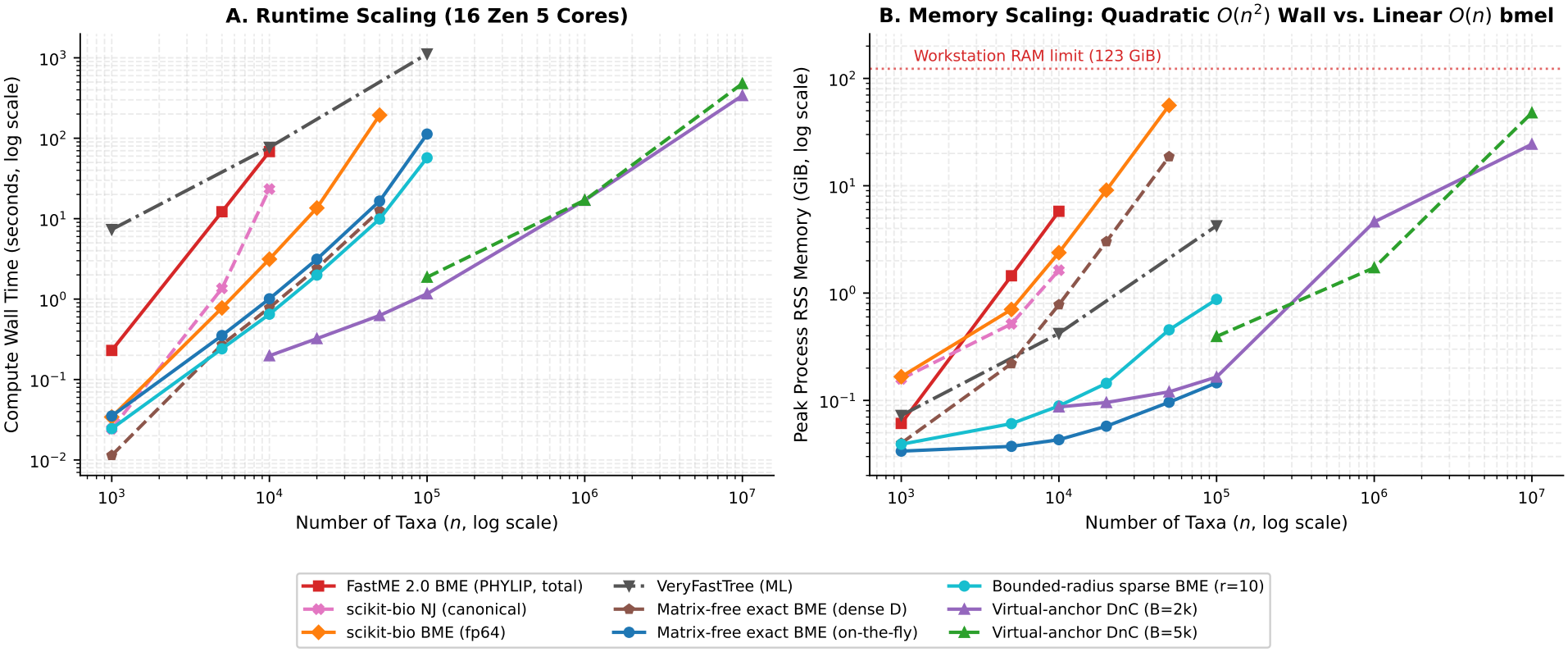
Runtime and memory scaling from 10^3^ to 10^7^ taxa on a 16-core workstation (123 GiB RAM). **(a)** Compute wall-clock time (seconds, log–log scale) comparing FastME 2.0 BME, `scikit-bio` canonical NJ and BME (`float64`), VeryFastTree (ML), matrix-free exact BME (from precomputed dense *D* and on-the-fly from compressed FASTA), bounded-radius sparse BME (*r* = 10), and virtual-anchor divide-and-conquer BME (*B* = 2,000 and 5,000 with BNNI). **(B)** Process-isolated peak RSS memory (GiB, log–log scale) under `/usr/bin/time -v`. Quadratic-*O*(*n*^2^) implementations approach or exceed the 123 GiB workstation ceiling above *n* = 50,000, whereas linear-space `bmel` scales smoothly to 10,000,000 taxa.

Table 4 extends scaling from 100,000 to 10,000,000 taxa—well beyond the *n* ≈ 75,000 double-precision RAM ceiling of quadratic `scikit-bio` BME on this 123 GiB workstation. At *n* = 100,000, matrix-free exact BME completes in 1.91 min and 0.15 GiB peak RSS (nRF = 0.0492), bounded-radius sparse BME (*r* = 10) finishes in 58.9 s (0.87 GiB, nRF = 0.0500), and end-to-end exact BME followed by matrix-free BNNI finishes in 4.85 min and 0.40 GiB RAM (nRF = 0.0324)—3.8× faster and 10.6× more memory-efficient than VeryFastTree (18.6 min, 4.24 GiB, nRF = 0.0189; note that VeryFastTree was run with default SH-like local branch support computation).

**Table 4:** Extreme-scale process-isolated runtime, peak RSS, and ground-truth accuracy (2,000-bp JC DNA, 16 Zen 5 cores). Multi-replicate entries (*n* = 100,000, 3 replicates) report means. VeryFastTree was executed with default SH-like local branch supports.

| Scale (*n*) | Method | Reps | Load | Compute | Total Wall | Peak RSS | nRF vs. True |
|---|---|---|---|---|---|---|---|
| 100,000 | VeryFastTree (ML) | 1 | — | 18.62 min | 18.62 min | 4.24 GiB | 0.0189 |
| 100,000 | **Matrix-free exact BME + BNNI** | 1 | 1.50 s | 4.82 min | **4.85 min** | **0.40 GiB** | **0.0324** |
| 100,000 | **Matrix-free exact BME** | 1 | 1.51 s | 1.88 min | **1.91 min** | **0.15 GiB** | **0.0492** |
| 100,000 | Bounded-radius sparse BME (*r* = 12) | 1 | 1.51 s | 61.1 s | 62.9 s | 1.63 GiB | 0.0493 |
| 100,000 | Bounded-radius sparse BME (*r* = 10) | 3 | 1.52 s | 57.1 s | 58.9 s | 0.87 GiB | 0.0500 |
| 100,000 | Virtual-anchor DnC + BNNI (*B* = 5k) | 3 | 1.50 s | 1.87 s | 3.64 s | 0.39 GiB | 0.1202 |
| 100,000 | Virtual-anchor DnC + BNNI (*B* = 2k) | 3 | 1.52 s | 1.17 s | 2.95 s | 0.17 GiB | 0.1491 |
| 1,000,000 | Virtual-anchor DnC + BNNI (*B* = 2k) | 1 | 14.6 s | 16.9 s | 33.9 s | 4.61 GiB | 0.2482 |
| 1,000,000 | Virtual-anchor DnC + BNNI (*B* = 5k) | 1 | 14.6 s | 17.0 s | 33.9 s | **1.72 GiB** | 0.2030 |
| 1,000,000 | **Virtual-anchor DnC + BNNI (***B* = 10**k)** | 1 | 14.7 s | 25.2 s | **42.2 s** | **1.94 GiB** | **0.1756** |
| 10,000,000 | **Virtual-anchor DnC + BNNI (***B* = 2**k)** | 1 | 2.45 min | 5.66 min | **8.50 min** | **24.4 GiB** | 0.4127 |
| 10,000,000 | **Virtual-anchor DnC + BNNI (***B* = 5**k)** | 1 | 2.44 min | 7.98 min | **10.81 min** | 47.8 GiB | **0.3298** |

At *n* = 1,000,000 taxa, virtual-anchor divide-and-conquer BME completes in 33.9 s (*B* = 5,000, 1.72 GiB RAM, nRF = 0.2030) or 42.2 s (*B* = 10,000, 1.94 GiB RAM, nRF = 0.1756). At *n* = 10,000,000 taxa (20 Gbp total alignment), virtual-anchor divide-and-conquer builds the complete tree directly from a 5.80 GiB (6.23 GB) gzipped FASTA file in 8.50 min total (5.66 min compute) and 24.4 GiB peak RSS (*B* = 2,000, nRF = 0.4127), or 10.81 min (7.98 min compute) and nRF = 0.3298 at *B* = 5,000. Two caveats emerge clearly at extreme scale: (i) under single-edge hard partitioning, nRF climbs progressively with recursion depth and alignment saturation (from 0.0761 at 10k to 0.1756–0.2482 at 1M and 0.3298–0.4127 at 10M); and (ii) peak RSS in `bmel` v0.4.0 exhibits a non-monotonic bump when many medium-sized subproblems (500 < |*C*_*e*_| ≤ 2,046) are eagerly materialized as dense sub-matrices onto the recursion work stack before being popped (e.g., 4.61 GiB at 1M, *B* = 2,000 vs. 1.72 GiB at 1M, *B* = 5,000, and 47.8 GiB at 10M, *B* = 5,000; equally present with `nni=False` at 4.67 GiB). We address both the stack-allocation fix and algorithmic remedies for boundary rigidity in Section 7.

### 6.3 Topological Accuracy: BME vs. Neighbor Joining Across Scale and Evolutionary Regimes

To evaluate phylogenetic accuracy against known ground truth, we simulated 65 datasets across 13 parameter regimes (5 replicates per regime at *n* = 100, 1,000, and 10,000, varying tree balance, sequence length, substitution model misspecification, and branch-length divergence; Section 8.3). Figure 4 and Table 5 demonstrate a pronounced, scale-amplified accuracy advantage of BME over canonical Neighbor Joining.

**Table 5:**
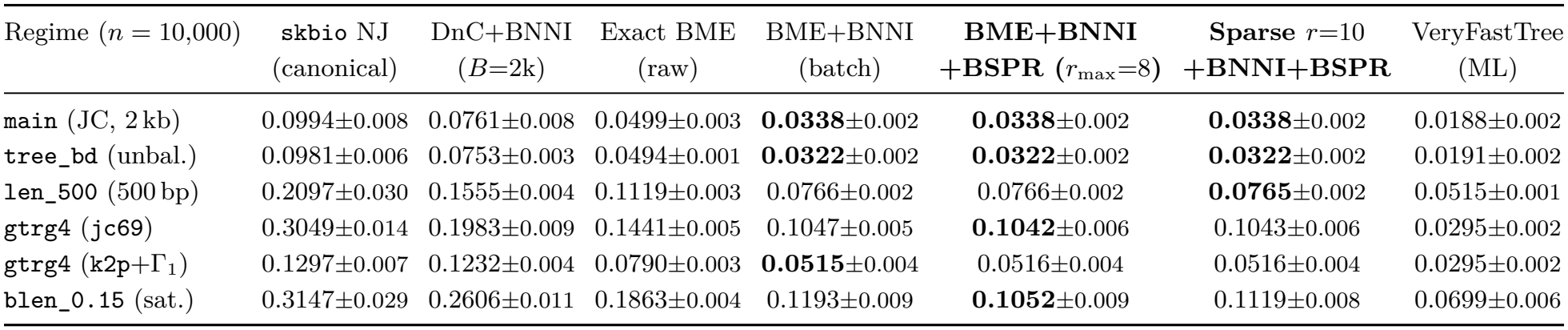
Normalized Robinson–Foulds error vs. ground-truth tree (mean ± sample SD across 5 replicates, matching Figure 4B) across all six *n* = 10,000 evaluations (five simulated evolutionary regimes, with GTR + Γ_4_ evaluated under both `jc69` and K2P + Γ_1_). Distance-based methods use identical pairwise matrices; VeryFastTree infers ML trees directly from alignments (JC on JC datasets; GTR on GTR + Γ_4_).

| Regime (*n* = 10,000) | skbio NJ<br>(canonical) | DnC+BNNI<br>(*B*=2k) | Exact BME<br>(raw) | BME+BNNI<br>(batch) | **BME+BNNI**<br>**+BSPR (***r*<sub>max</sub>=8**)** | **Sparse** *r*=10<br>**+BNNI+BSPR** | VeryFastTree<br>(ML) |
|---|---|---|---|---|---|---|---|
| main (JC, 2 kb) | 0.0994±0.008 | 0.0761±0.008 | 0.0499±0.003 | **0.0338**±0.002 | **0.0338**±0.002 | **0.0338**±0.002 | 0.0188±0.002 |
| tree_bd (unbal.) | 0.0981±0.006 | 0.0753±0.003 | 0.0494±0.001 | **0.0322**±0.002 | **0.0322**±0.002 | **0.0322**±0.002 | 0.0191±0.002 |
| len_500 (500 bp) | 0.2097±0.030 | 0.1555±0.004 | 0.1119±0.003 | 0.0766±0.002 | 0.0766±0.002 | **0.0765**±0.002 | 0.0515±0.001 |
| gtrg4 (jc69) | 0.3049±0.014 | 0.1983±0.009 | 0.1441±0.005 | 0.1047±0.005 | **0.1042**±0.006 | 0.1043±0.006 | 0.0295±0.002 |
| gtrg4 (k2p+Γ<sub>1</sub>) | 0.1297±0.007 | 0.1232±0.004 | 0.0790±0.003 | **0.0515**±0.004 | 0.0516±0.004 | 0.0516±0.004 | 0.0295±0.002 |
| blen_0.15 (sat.) | 0.3147±0.029 | 0.2606±0.011 | 0.1863±0.004 | 0.1193±0.009 | **0.1052**±0.009 | 0.1119±0.008 | 0.0699±0.006 |

**Figure 4:**
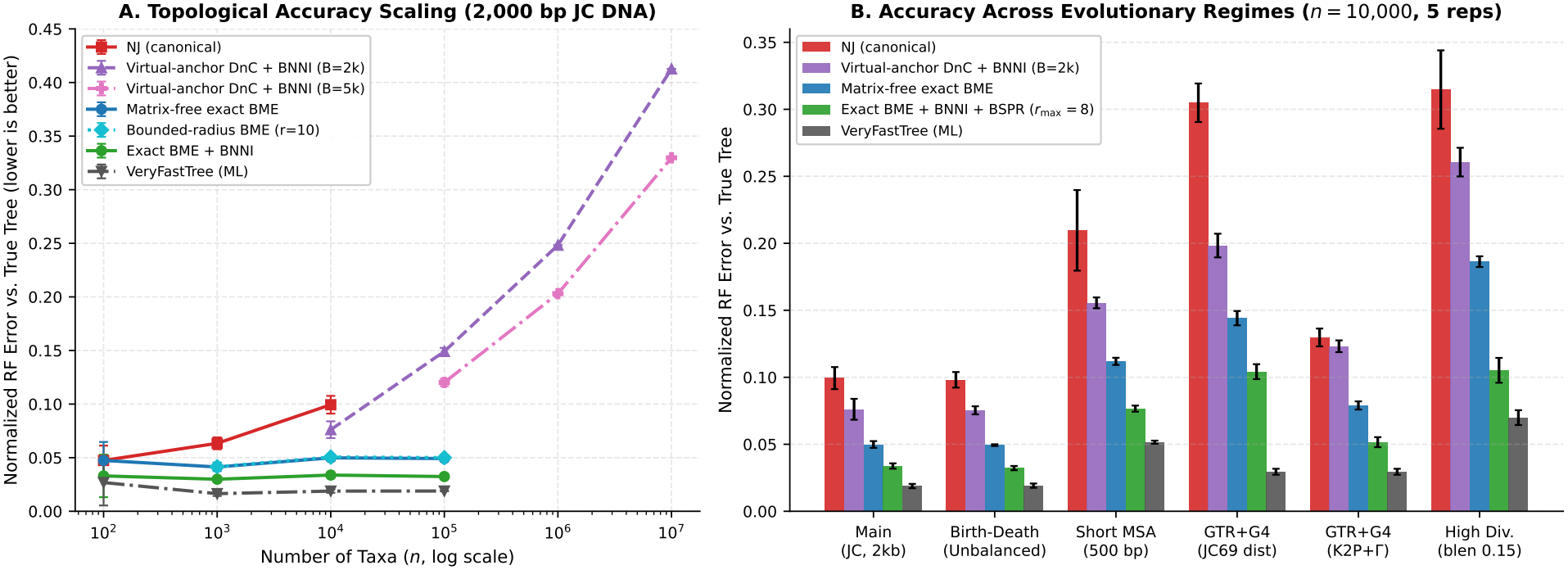
Ground-truth topological accuracy (normalized RF error, lower is better) across scale and evolutionary regimes. **(a)** Accuracy scaling on 2,000-bp Jukes–Cantor DNA trees from *n* = 100 to 10,000,000 (mean± sample SD where ≥3 replicates were run). Canonical NJ degrades sharply as *n* increases, whereas matrix-free exact BME, bounded-radius sparse BME (*r* = 10), and exact BME + BNNI remain flat out to *n* = 100,000; virtual-anchor DnC + BNNI is plotted separately for fixed backbone sizes *B* = 2,000 (10k–10M) and *B* = 5,000 (100k–10M). **(B)** One-factor sensitivity sweep at *n* = 10,000 (mean ± sample SD across 5 replicates) spanning tree imbalance (birth–death), short alignments (500 bp), model misspecification (GTR + Γ_4_ inferred under JC69 vs. K2P + Γ_1_), and high divergence/saturation (mean branch length 0.15).

Four central empirical trends emerge:

1. **Canonical NJ degrades with** *n*, **whereas exact BME stays flat or improves:** Under the main 2,000-bp JC setting, canonical NJ’s nRF more than doubles from 0.0474 (*n* = 100) to 0.0634 (1k) and 0.0994 (10k; FastME BioNJ exhibits virtually the same degradation, rising from 0.0454 to 0.0578 and 0.1019 on `rep0`). By contrast, matrix-free exact BME holds flat at 0.0474 → 0.0413 → 0.0499 → 0.0492 (100k), and exact BME + BNNI holds flat at 0.0330 → 0.0299 → 0.0338 → 0.0324 (100k)—a 2.94× error reduction over NJ at *n* = 10,000. This divergence reflects a fundamental mathematical property of the two criteria: NJ’s *Q*-criterion averages uniformly over all *O*(*n*) remaining taxa, allowing distant, high-variance or saturated pairs (whose prevalence grows with tree diameter ∼ 2 log_2_ *n*) to swamp local signal, whereas Pauplin’s 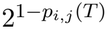 weighting exponentially localizes BME so denser taxon sampling stabilizes or even sharpens local topology (e.g., on 500-bp alignments, BME+BNNI+BSPR *improves* from nRF = 0.0839 at 1k to 0.0766 at 10k while NJ degrades from 0.1466 to 0.2097).
2. **BME + BNNI + BSPR cuts error** 2.5×**–**3.0× **across every** 10,000**-taxon evaluation:** Across all six *n* = 10,000 evaluations (five simulated regimes, with GTR+Γ_4_ tested under both `jc69` and K2P +Γ_1_; Table 5), exact BME + BNNI + BSPR (*r*_max_ = 8) reduces nRF by 2.52×– 3.04× relative to canonical NJ (1.75×–3.12× with *r*_max_ = 8 and up to 3.43× with unbounded BSPR across the eight *n* = 1,000 evaluations, where batched `bmel` BME+BNNI+BSPR matches FastME 2.0 BME+NNI+SPR within ≤ 0.0004 nRF on seven of eight evaluations and within 0.0010 nRF under unbounded heavy-light BSPR on saturated `blen_0.15`, with minor differences arising from simultaneous batching vs. serial steepest descent). Under GTR + Γ_4_ misspecification, using `k2p` with Γ rate heterogeneity (*α* = 1) halves BME+BNNI+BSPR error relative to JC69 (0.1042 → 0.0516), closing over 70% of the gap between NJ and full GTR maximum likelihood (VeryFastTree, 0.0295). On strongly saturated data (mean branch length 0.15), BSPR delivers substantial additional gains beyond BNNI alone (0.1193 → 0.1052 at 10k; at 1k, unbounded heavy-light BSPR further improves over *r*_max_ = 8 from 0.0650 to 0.0592).
3. **Bounded-radius sparse BME matches exact BME across regimes:** Bounded-radius sparse BME (*r* = 10) followed by BNNI+BSPR matches exact BME+BNNI+BSPR to ≤ 0.0001 nRF on five of the six 10,000-taxon regimes, with a modest gap only under extreme saturation (blen = 0.15: 0.1119 vs. 0.1052, largely closed by *r* = 12 at 0.1064).
4. **Even** *O*(*n* log *n*) **virtual-anchor DnC outperforms canonical NJ at** *n* = 10,000, **and multi-start tree-fusing improves unpolished starts:** At *n* = 10,000, virtual-anchor DnC (*B* = 2,000) + BNNI runs in 0.22–0.28 s yet outperforms *O*(*n*^3^) canonical NJ across every single regime (e.g., 0.0761 vs. 0.0994 on `main`, 0.1983 vs. 0.3049 on misspecified GTR + Γ_4_, 0.1555 vs. 0.2097 on 500-bp alignments). Separately, fusing *K* = 5 randomized taxon-order starts via `bmel.fuse` consistently improves accuracy and Pauplin length over single-start raw BME across every tested regime (e.g., 0.0499 → 0.0465 on `main_n10k`; 0.1501 → 0.1186 on saturated `blen_0.15_n1k`), though local BNNI/BSPR polishing from a single start remains both faster and more accurate than fusing unpolished starts.

### 6.4 Isolated BNNI/BSPR Refinement Speedup and Multi-Core Strong Scaling

To benchmark tree rearrangement without confounding by initial tree construction, we precomputed a single shared starting tree via `scikit-bio` NJ at *n* ∈ {1,000, 2,000, 5,000, 10,000} (so every implementation starts far from the BME optimum and executes substantial rearrangements) and ran each BNNI and BSPR engine in a process-isolated child under `/usr/bin/time -v` (Figure 5A and Table 6).

**Table 6:** Isolated BNNI and BSPR refinement time and peak RSS from shared `scikit-bio` NJ starting trees (16 Zen 5 cores; end-to-end PHYLIP wall time for FastME 2.0, compute time for `scikit-bio` and `bmel`). Here unb denotes unbounded BSPR and r8 denotes bounded-radius BSPR (*r*_max_ = 8). All methods within each (*n*, task) row converge to virtually identical Δ*L* vs. starting tree (within ≤ 0.001%: −0.103% at 1k, −0.199% at 2k, −0.263% at 5k, −0.384% at 10k).

| Task | *n* | FastME 2.0 | skbio main | bmel exact | **bmel batch** | **bmel batch** |
|  |  | (PHYLIP, total) | (in-mem, exact) | (dense *D*) | **(dense *D*)** | **(matrix-free)** |
|---|---|---|---|---|---|---|
| BNNI | 1,000 | 0.15 s (63 MiB) | 0.01 s (177 MiB) | 0.002 s (43 MiB) | 0.002 s (43 MiB) | 0.004 s (37 MiB) |
| BNNI | 2,000 | 0.71 s (240 MiB) | 0.03 s (247 MiB) | 0.007 s (68 MiB) | 0.019 s (69 MiB) | 0.015 s (41 MiB) |
| BNNI | 5,000 | 5.24 s (1.45 GiB) | 0.17 s (733 MiB) | 0.04 s (236 MiB) | **0.03 s (237 MiB)** | **0.08 s (52 MiB)** |
| BNNI | 10,000 | — | 0.67 s (2.40 GiB) | 0.25 s (820 MiB) | **0.11 s (823 MiB)** | **0.37 s (73 MiB)** |
| BSPR | 1,000 | 2.53 s (117 MiB) | 0.09 s (177 MiB) | 0.10 s (44 MiB) | 0.02 s unb / 0.005 s r8 (43 MiB) | 0.06 s r8 (37 MiB) |
| BSPR | 2,000 | 35.2 s (455 MiB) | 1.00 s (248 MiB) | 0.84 s (75 MiB) | **0.04 s unb / 0.02 s r8** (75 MiB) | 0.23 s r8 (42 MiB) |
| BSPR | 5,000 | — | 18.7 s (735 MiB) | — | **0.28 s unb / 0.18 s r8** (258 MiB) | **1.00 s r8 (55 MiB)** |
| BSPR | 10,000 | — | — | — | **1.59 s unb / 0.88 s r8** (868 MiB) | **4.05 s r8 (77 MiB)** |

**Figure 5:**
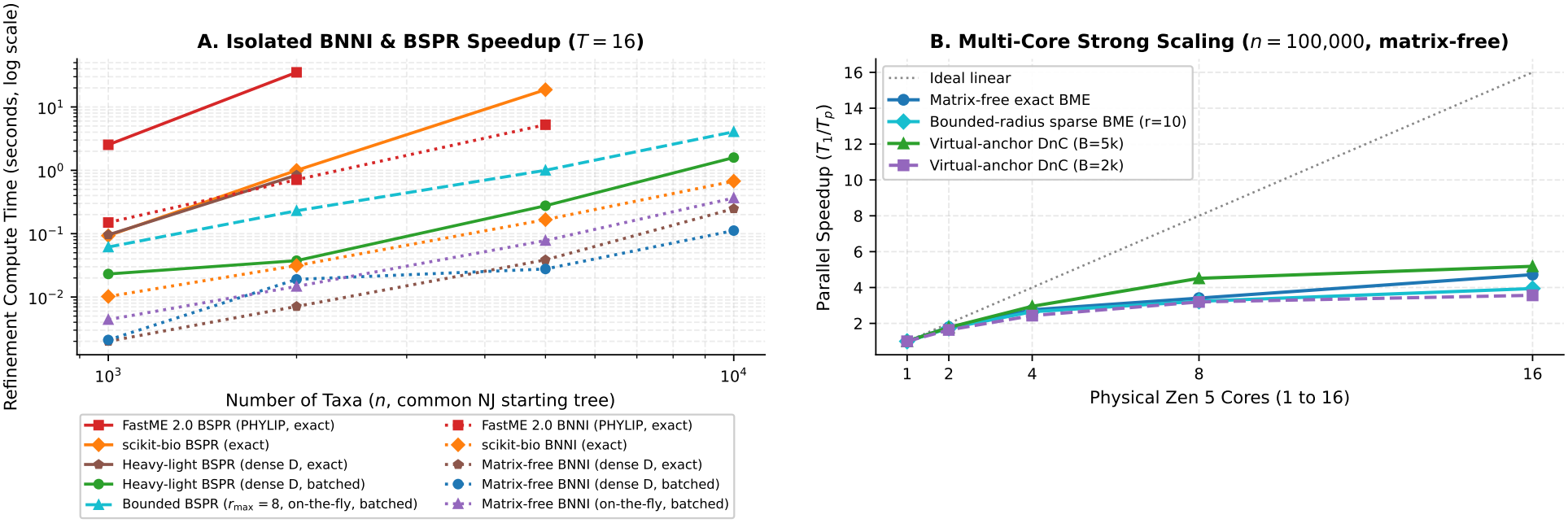
Isolated BNNI/BSPR refinement speedup and multi-core strong scaling. **(a)** Compute time (log–log scale, 16 Zen 5 cores; end-to-end PHYLIP wall time for FastME 2.0) for BNNI (dotted) and BSPR (solid/dashed) starting from identical precomputed `scikit-bio` NJ trees across *n* = 1,000–10,000, contrasting both exact steepest-descent (`batch=False`) and collision-free batched (`batch=True`, including bounded-radius *r*_max_ = 8) `bmel` engines against exact steepest descent in FastME 2.0 and `scikit-bio`. **(B)** Strong parallel scaling (*T*_1_*/T*_*p*_) across 1–16 physical Zen 5 cores pinned via `taskset` on *n* = 100,000 (2,000-bp JC DNA, matrix-free).

All implementations converge to virtually identical balanced tree lengths (Δ*L* matching to 0.000%–0.001% across tools). For BNNI at *n* = 5,000 (where FastME 2.0 completes in 5.24 s end-to-end PHYLIP wall time and 1.45 GiB RAM), `scikit-bio` runs in 0.17 s compute (733 MiB); bmel pushes further to 0.04 s (exact steepest descent, 4.3× faster than `scikit-bio`) and 0.03 s (batched, 6.0× faster than `scikit-bio`) at 3.1× less RAM than `scikit-bio`, while matrix-free on-the-fly BNNI runs in 0.08 s and 51.8 MiB (28.6× less RAM than FastME 2.0, 14.2× less than `scikit-bio`). At *n* = 10,000, matrix-free BNNI (0.37 s, 73.4 MiB) remains 1.8× faster than in-memory `scikit-bio` BNNI (0.67 s, 2.40 GiB) at 33.5× less memory. (At *n* = 2,000, batched dense BNNI at 0.019 s is briefly slower than serial exact BNNI at 0.007 s because the heuristic rebuild threshold triggered a full (***δ***_2_, ***δ***_3_) refresh on a small swap set.)

The gains for BSPR are even larger, reflecting both Δ-elimination and simultaneous move batching. At *n* = 2,000 (where FastME 2.0 requires 35.2 s end-to-end PHYLIP time and 455 MiB RAM), exact steepest-descent heavy-light BSPR (0.84 s, 74.9 MiB) matches exact steepest-descent `scikit-bio` BSPR (1.00 s, 247.5 MiB) in exactness and slightly exceeds its speed while using 3.3× less RAM; enabling collision-free batched rounds drops compute time to 0.04 s (0.0375 s raw; unbounded, 26.6× faster than exact steepest-descent `scikit-bio`) and 0.02 s (*r*_max_ = 8). At *n* = 5,000, batched heavy-light BSPR finishes in 0.28 s (unbounded) and 0.18 s (*r*_max_ = 8)—68×– 104× faster than in-memory exact steepest-descent `scikit-bio` BSPR (18.7 s), while matrix-free bounded BSPR (*r*_max_ = 8) completes in 1.00 s and 54.8 MiB (18.7× faster and 13.4× lower RAM than in-memory `scikit-bio`). At *n* = 10,000, `bmel` finishes batched unbounded BSPR in 1.59 s (dense) and bounded BSPR in 0.88 s (dense) or 4.05 s in just 76.7 MiB RAM (matrix-free).

Finally, Figure 5B reports strong parallel scaling across *T* ∈ {1, 2, 4, 8, 16} physical Zen 5 cores at *n* = 100,000 (matrix-free). Compute time drops monotonically from 532.2 s (*T* = 1) to 112.8 s (*T* = 16, 4.72×) for exact BME, from 224.7 s to 57.0 s (3.94×) for bounded-radius sparse BME (*r* = 10), and from 9.62 s to 1.86 s (5.18×) for virtual-anchor DnC (*B* = 5,000), with virtually flat peak RSS across all thread counts (150 MiB, 896 MiB, and 404 MiB, respectively). Sub-linear speedup beyond 4–8 cores on this desktop workstation reflects three hardware factors: (i) saturation of its 2-channel DDR5 memory bandwidth (∼ 80 GB/s) by Zen 5 AVX-512 `vpopcntdq` bitplane streaming; (ii) frequency scaling from 5.75 GHz single-core boost down to ∼ 4.35 GHz under all-core AVX-512 load (bounding ideal 16-core speedup to ∼ 12.1×); and (iii) serial per-insertion topology updates plus cross-chiplet barrier latency between the two 8-core CCDs (which slightly slows sub-second 10k kernels at *T* = 16 relative to *T* = 8, while accelerating larger 100k runs). Multi-socket server processors with high channel counts (e.g., 24-channel EPYC) are expected to extend strong scaling substantially further.

## 7 Discussion

### 7.1 A Unified Linear-Space Architecture for Balanced Minimum Evolution

For nearly a quarter-century since Desper and Gascuel (2002), distance-based phylogenetics under BME has faced a stark practical barrier: although its statistical consistency and empirical accuracy rivaled or exceeded Neighbor Joining and even likelihood methods on large trees (Mihaescu et al., 2009; Gonnet, 2012; Bordewich and Mihaescu, 2013; Spirin et al., 2024; Wright, 2026), every exact implementation remained bound to two *O*(*n*^2^) matrices—the input distance matrix *D* and the internal subtree-distance matrix Δ. Indeed, Desper and Gascuel (2002) explicitly noted that exact BME appeared to require keeping the full matrix Δ throughout tree construction. Our preceding parallelization study (Tapo and Zhu, 2026) removed major engineering bottlenecks within that classical architecture, yet still required *O*(*n*^2^ log *n*) average-case time and over a terabyte of RAM on 190,000 bacterial genomes.

This work shows that the *O*(*n*^2^) matrix Δ is never mathematically necessary for exact BME. Because Step 2 branch evaluation and final Pauplin branch lengths depend strictly on the *O*(*n*) distant-2 vectors ***δ***_2_—and because Step 3’s exact update requires only a single cross-block pass over the smaller side *A* of the insertion bipartition—matrix-free exact BME simultaneously collapses working memory from *O*(*n*^2^) to *O*(*n*) and improves Yule–Harding average-case time from *O*(*n*^2^ log *n*) to *O*(*n*^2^). Crucially, because taxon-addition BME treats *D* as strictly read-only, eliminating Δ immediately enables matrix-free, on-the-fly distance evaluation from alignments, genome sketches, or continuous feature tables, removing the second *O*(*n*^2^) memory wall as well.

Moreover, the exact same *O*(*n*) ***δ***_2_ algebra unifies the full phylogenetic toolkit: adding distant-3 corner vectors (***δ***_3_) yields *O*(*n*)-space exact BNNI; scheduling bottom-up subtree rows heavy-child-first yields *O*(*n* log *n*)-space, *O*(*n*^2^)/round exact unbounded BSPR; reusing Steps 1 and 2 without tree mutation yields exact fixed-backbone phylogenetic placement; telescoping ***δ***_2_-based branch lengths yields exact multi-start BME tree-fusing; and promoting backbone subtrees (*e*^U^, *e*^L^) into virtual anchor taxa yields recursive *O*(*n* log *n*) divide-and-conquer BME with exact additive recovery and non-expansive noise propagation.

### 7.2 Contrast with Agglomerative Methods and Scalable Competitors

Agglomerative clustering methods—from UPGMA (Gronau and Moran, 2007) to NJ (Saitou and Nei, 1987) and decades of accelerated NJ implementations (Gascuel, 1997; Simonsen et al., 2008; Wheeler, 2009; Wang et al., 2023; Clausen, 2023)—remain widely used, yet face a structural memory barrier: merging arbitrary clusters globally and mutating inter-cluster distances in place forces Θ(*n*^2^) storage for every exact in-memory agglomerative algorithm (with external-memory methods such as NINJA and MC-UPGMA (Wheeler, 2009; Loewenstein et al., 2008) lowering RAM only by streaming across Θ(*n*^2^) disk storage).

Recent attempts to scale NJ highlight the resulting trade-offs. Dynamic NJ and Heuristic NJ (Clausen, 2023) accelerate cluster search yet still retain an *O*(*n*^2^) lower-triangular distance matrix (with Dynamic NJ’s pruning bound additionally assuming metric, non-negative distances). Conversely, Sparse NJ (Kurt et al., 2024) avoids dense matrices via recursive centroid sampling, yet its enhanced variant still requires *O*(*n* log *n*) working space for an initial 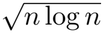 -taxon NJ backbone and suffers substantial topological degradation on both simulated and empirical benchmarks, while FastTree’s profile-based NJ (Price et al., 2010) is restricted to aligned sequences and retains *O*(*n*^1.5^) working space. By contrast, matrix-free exact BME requires *no* metricity or non-negativity assumptions, uses strictly *O*(*n*) working memory, and pairs cleanly with bounded-radius sparse BME for strictly single-pass streaming and with virtual-anchor divide-and-conquer for *O*(*n* log *n*) million-taxon scaling across arbitrary dissimilarity types.

### 7.3 Limitations and Future Algorithmic Directions

Four practical and algorithmic frontiers emerge directly from our theoretical analysis and extreme-scale benchmarks:

1. **Cache-friendly sparse neighborhoods and lazy stack materialization in dnc:** Our benchmarks at *n* = 10^5^–10^7^ highlighted two low-level memory bottlenecks. First, in bounded-radius sparse BME (*r* = 10), storing all pairs within radius *r* in a single flat open-addressing hash table (`uint64` key + `float64` value) grows from ∼ 0.9 GiB at *n* = 10^5^ to ∼ 9 GiB at *n* = 10^6^, overflowing desktop L3 caches and incurring random DRAM latency stalls; replacing the global hash table with tree-local contiguous `uint32+float32` neighbor buckets (a 4× footprint reduction converting random probes into sequential cache-line scans) or choosing smaller radii (*r* ∈ {6, 8}) will directly relieve this bottleneck, while on compact bit-packed alignments at *n* ≥ 5 × 10^5^ matrix-free exact BME already avoids hash-table overhead entirely. Second, in `bmel` v0.4.0’s `dnc` scheduler, medium-sized base-case clusters (500 < |*C*_*e*_| ≤ 2,046) are eagerly materialized as dense (|*C*_*e*_|+2)×(|*C*_*e*_|+2) sub-matrices and pushed onto the explicit work stack *before* solving any child (explaining the non-monotonic RSS bump at 1M, *B* = 2k [4.61–4.67 GiB regardless of nni] and 10M, *B* = 5k [47.8 GiB]); deferring dense sub-matrix materialization until each cluster is popped from the stack restores strictly *O*(*n* + *B*^2^) working RAM.
2. **Softening divide-and-conquer boundary rigidity in** *O*(*n* log *n*) **time:** Like DIPPER (Walia et al., 2026) and fixed-backbone placement grafting (Balaban et al., 2022), our current virtual-anchor divide-and-conquer algorithm partitions queries strictly onto single backbone branches: if estimation noise routes two sister queries near a short backbone vertex onto adjacent backbone branches, they enter disjoint subproblems and cannot reunite. Our extreme-scale simulations expose this accuracy ceiling directly: whereas exact BME + BNNI holds flat at nRF ≈ 0.032–0.034 up to *n* = 100,000, single-edge hard-partition dnc climbs from 0.076 (10k) to 0.176–0.203 (1M) and 0.330–0.413 (10M) as recursion depth and pairwise sequence saturation grow. Classical remedies such as Rec-I-DCM3 (Roshan et al., 2004) and DACTAL (Nelesen et al., 2012) rely on overlapping subsets and iterative global refinement, which would revert to *O*(*n*^2^) time under global exact BME initialization. Two BME-native extensions preserve *O*(*n* log *n*) scaling: (a) *multi-edge virtual-anchor bundles* (analogous to uDance and GTM; Balaban et al., 2024; Smirnov and Warnow, 2020), grouping adjacent backbone branches into connected bundles bounded by *k* + 1 virtual anchors; and (b) *virtual-anchor local boundary polish* or multi-scale condensed-window refinement (complementing GPU multi-scale windowed SPR; Bhatt et al., 2026), applying exact BNNI/BSPR within constant-radius neighborhoods around spliced backbone junctions using depth-truncated Pauplin anchor representatives (*O*(*n*) per round).
3. **Matrix-free alternating coordinate-descent TBR:** Classical Tree Bisection and Reconnection (TBR) evaluates *O*(*n*^3^) move triples per round, and prior studies on smaller trees reported modest gains over NNI+SPR (Whelan and Money, 2010). Under matrix-free BME, bisecting branch *e* into (*T*_1_, *T*_2_) and fixing a reconnection edge *e*_2_ ∈ *T*_2_ collapses *T*_2_ into a single virtual taxon, finding the globally optimal 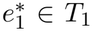 in *O* (|*T*_1_|) time after computing the cross-block distances *D*[*T*_1_, *T*_2_] in *O*(|*T*_1_| · |*T*_2_|) time; fixing 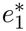 then optimizes 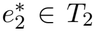 symmetrically. Iterating to a fixed point strictly decreases *L*(*T* ) and dominates SPR in *O*(*n*) memory, and becomes sub-cubic when restricted to bounded-radius bisections or approximated via depth-truncated virtual-anchor representatives.
4. **Sub-quadratic balanced-profile BME for continuous embeddings:** For non-linear evolutionary distance models, sub-quadratic scaling relies on divide-and-conquer with constant factor *B*. For high-dimensional continuous embeddings and multi-omics tables (*X* ∈ ℝ^*n*×*d*^) under inner-product-decomposable dissimilarities—including squared Euclidean distance (as modeled by Bonsai; de Groot et al., 2026), cosine distance on protein language model embeddings, and squared Aitchison distance on compositional microbiomes—exact balanced subtree profiles 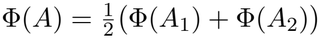 evaluate any subtree distance *δ*_*A,B*_ in *O*(*d*) time. Combining balanced profiles with top-down beam search and *O*(*nd*)-per-pass global refinement opens an *O*(*n* log *n* · *d*) matrix-free tree inference framework across broader data-science domains, which we will pursue in a companion study.

Finally, the benchmarks reported here focus on controlled ground-truth DNA simulations on a single 16-core workstation to establish exactness, asymptotic memory/time scaling, and accuracy relative to canonical NJ, FastME 2.0, `scikit-bio`, and VeryFastTree. Ongoing benchmark extensions will evaluate large-scale empirical biological repositories (SILVA 138.2 SSU/LSU, GTDB R232 bacterial and archaeal genomes, and Pfam mega-families; Chuvochina et al., 2026; Parks et al., 2026; Paysan-Lafosse et al., 2025), multi-socket high-bandwidth server scaling (up to 128 EPYC cores), phylogenetic placement versus APPLES-2 (Balaban et al., 2022), and additional scalable NJ heuristics (RapidNJ, DecentTree, and DIPPER; Simonsen et al., 2008; Wang et al., 2023; Walia et al., 2026).

## 8 Software Implementation and Methods

To separate mathematical principles from low-level engineering, this section summarizes the data structures, on-the-fly distance engine, parallelization strategies, and benchmark protocol implemented in `bmel`.

### 8.1 The bmel Software Architecture and Implementation

The bmel package is written in Python (≥ 3.11) and Cython (≥ 3.1) with OpenMP multithreading and NumPy (≥ 2.0) as its sole hard dependency. It exposes unified Python and CLI entry points mapping directly to Sections 3–5: `bme` (matrix-free exact and bounded-radius sparse construction), `nni` (matrix-free exact BNNI), `spr` (heavy-light exact and bounded-radius BSPR), `place` (exact fixed-backbone placement with .`jplace` v3 JSON export (Matsen et al., 2012) and *O*(*B* + *Q*) grafting), `fuse` (multi-start BME tree-fusing using deterministic 128-bit XOR clade split hashing), and dnc (recursive virtual-anchor divide-and-conquer).

#### Flattened tree storage and numerical safeguards

Following Tapo and Zhu (2026), the rooted tree of *N* = 2*n* − 3 nodes is stored in preallocated contiguous NumPy arrays (topology links, incrementally maintained preorder traversal, clade sizes, and node depths) with zero manual C heap allocations and `nogil` Cython kernels. While input distances may reside in `float32` or `float64`, all objective values *L*(*T* ), length changes Δ*L*, and *δ*_2_/*δ*_3_ refinement arrays accumulate strictly in `float64` to prevent rounding drift or NNI/SPR cycling, and every simultaneous batched round (`batch=True`) checks exact global `float64` *L*(*T* ) decrease with automatic fallback to the top single move.

#### Matrix-free LazyDistanceMatrix and bit-packed alignment kernels

To eliminate *O*(*n*^2^) input matrices, `bmel` implements an immutable `LazyDistanceMatrix` interface exposing uniform prefix-row and cross-block queries across dense arrays, read-only memory-mapped files, zero-densification upper/lower triangular matrices, feature/embedding matrices, arbitrary Python callables, and sequence alignments (supporting plain and `.gz/.xz/.bz2` FASTA and PHYLIP inputs). For alignments, single-pass streaming removes uninformative columns and encodes sequences compactly:

- **DNA/RNA (3-bitplane** `uint64` **packing):** Every 64 aligned sites pack into three 64-bit words (valid, purine/pyrimidine, and `A/C` vs. `G/T`; 2-bitplane packing when all sites are valid), reducing shared valid sites, transitions, and transversions to branchless bitwise operations and 64-bit hardware `popcount` across portable Cython/OpenMP loops. Supported models include *p*-distance, Jukes–Cantor (`jc69`; Jukes and Cantor, 1969), Kimura 2-parameter (`k2p`; Kimura, 1980), and Felsenstein 1981 (`f81`; Felsenstein, 1981), with optional Gamma heterogeneity and explicit `max_dist` clamping for saturated or zero-overlap pairs (Lacey and Chang, 2006).
- **Proteins (1-byte canonical packing):** Canonical amino acids map to `1..20` (gaps/ambiguities to 0), enabling branchless 255-site chunked auto-vectorized accumulation for *p*-distance, `jc20`, and Hamming distance.

For example, in 3-bitplane form, an alignment of 50,000 sequences across 18,018 informative sites occupies only 323 MiB (3 × 8 B per 64-site word), enabling end-to-end matrix-free inference well within standard workstation memory.

#### Parallel tree traversals, sparse hash table, and hybrid divide-and-conquer scheduling

To scale cleanly across *T* CPU threads while preserving deterministic preorder tie-breaking:

- **Clade-chunked BME traversals:** The preorder array is partitioned into *O*(*T* ) balanced clade chunks plus an *O*(*T* log *k*) upper trunk, fusing top-down 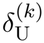 with Step 2 branch evaluation and fusing Step 3 subtree propagation with *δ*_2_ updates. For internal insertions (*s*_*k*_ > 1), Eq. (13) executes in one unit-stride column-sliced pass over *D*[*A, B*] (setting *w*_*B*_(*j*) = 0 for *j* ∈ *A* to avoid indirect gathers) with 4-way register blocking and L1-resident thread-local buffers.
- **Open-addressing** Δ_*r*_ **table:** Disjoint subtree pairs {*u, v*} are indexed directly by their unoriented node IDs in {0, …, *N* − 1} (which uniquely identify both incomparable pairs (*u*^L^, *v*^L^) and ancestor–descendant pairs (*u*^U^, *v*^L^)) and packed into 64-bit keys (min(*u, v*) ≪ 32) | max(*u, v*) inside a power-of-two linear-probing hash table (SplitMix finalizer) with empty and deleted-slot sentinels, rehashing in place at 65% total load (doubling capacity only above 45% live occupancy, otherwise purging deleted slots).
- **Parallel BSPR and hybrid dnc:** In matrix-free lazy mode, parallelizing BSPR across *T* threads uses a single shared Pass-1 heavy-light stack pool plus *O*(*Tn*) thread-local Pass-2 workspace, giving *O* ((*T* +log *n*) *n*) working RAM; in dense in-memory mode, per-thread Pass-1 row pools parallelize subtrees concurrently in *O*(*Tn* log *n*) working RAM. In the internal BSPR engine (`_bspr_dfree(…, delta_r_init=…)`), supplying a prebuilt Δ_*r*_ table with *r* ≥ *r*_max_ + 2 evaluates Round 1 directly on Δ_*r*_ in *O*(*C*_*r*_*n*) time before transitioning to the heavy-light engine capped at *r*_max_ (not yet exposed as a top-level CLI flag in v0.4.0). In `dnc`, small base-case edge clusters (2 ≤ |*C*_*e*_| ≤ 500, |*C*_*e*_| + 2 ≤ *B*) execute concurrently across a thread pool sorted largest-first using single-threaded kernels, while large or recursive clusters run sequentially with full internal OpenMP parallelism.

### 8.2 Input Deduplication and Taxon-Order Hygiene

Because balanced leaf weights sum to 1 within every binary subtree, replacing *k* strictly identical sequences (*d*(*x*_*i*_, *x*_*j*_) = 0 and *d*(*x*_*i*_, *y*) = *d*(*x*_1_, *y*) for all *y*) by a single representative *x*_1_ during inference and re-attaching them afterward as a balanced binary subtree of zero-length branches (depth ⌈log_2_ *k*⌉) leaves the global Pauplin objective *L*(*T* ) and every branch length of the unique-taxon tree strictly invariant for any fixed topology (and preserves greedy BME exactness on additive/consistent inputs)—unlike OLS or NJ, where duplicate clones alter clade weights. Because verifying full row identity in a precomputed distance matrix costs *O*(*n*^2^) (and *d*_*i,j*_ = 0 alone is unsound under pairwise deletion with gaps), `bmel` offers optional *O*(*nL*) row-hash deduplication strictly for raw alignments and feature tables.

For publication benchmarks comparing phylogenetic tools, we pre-deduplicate and pre-shuffle input alignments once upstream using a documented random seed so that arbitrary resolutions of zero-length duplicate polytomies do not distort unweighted Robinson–Foulds distances and every competing method receives the same taxonomically unbiased input order (with an explicit sorted-versus-shuffled ablation planned for our empirical biological benchmark suite).

### 8.3 Benchmark Hardware, Datasets, and Evaluation Protocol

All benchmark scripts, dataset manifests, raw result tables, and figure-generation code are archived in the companion repository `bmel-paper` (https://github.com/qiyunzhu/bmel-paper).

• **Hardware and process isolation:** All timings and memory measurements were executed on a dedicated Linux workstation equipped with a single AMD Ryzen 9 9950X processor (Zen 5, 16 physical cores / 32 threads across two 8-core CCDs, 64 MB combined L3 cache, native AVX-512 with `avx512_vpopcntdq`, 5.75 GHz single-core boost / ∼ 4.35 GHz all-core AVX-512), 123 GiB DDR5 RAM (2 channels), and NVMe SSD scratch storage. Every scalability, tool-comparison, refinement, and thread-scaling run executed in a fresh child process under /usr/bin/time -v with explicit per-child CPU affinity pinning (`taskset -c 0-(T-1`), `OMP_NUM_THREADS=T`, `OMP_PROC_BIND=close`, OMP_PLACES=cores) to avoid single-core affinity inheritance from parent `libgomp` initialization.

• **Simulated ground-truth DNA benchmark suite:** Using AliSim inside IQ-TREE 3 v3.1.4 (Ly-Trong et al., 2022; Wong et al., 2026), we generated 70 simulated DNA alignments across 16 parameter groups (pre-shuffled once per dataset with a fixed deterministic seed so every tool receives identical unbiased taxon order):

– *Main scaling axis:* Yule–Harding trees (yh), Jukes–Cantor (JC) model, sequence length *L* = 2,000 bp, exponentially distributed branch lengths with mean 0.05 (rlen 0.001 0.05 1.0; calibrated so typical Yule–Harding pairwise path lengths at *n* = 10^4^–10^6^ remain largely below the *p* = 0.75 JC69 saturation boundary while remaining challenging), across *n* ∈ {100, 1k, 10k} (5 replicates each), *n* = 100k (3 replicates), and *n* ∈ {1M, 10M} (1 replicate each). Intermediate tool-comparison sizes (*n* ∈ {2k, 5k} and {20k, 50k} in Tables 3 and 6) were formed as prefix slices of the pre-shuffled `main_n10k.rep0` and `main_n100k.rep0` alignments.

– *One-factor sensitivity sweeps (n* = 1,000 *and n* = 10,000, *5 replicates each):* holding all other main parameters fixed while varying (a) substitution model to GTR + Γ_4_ (evaluated under both misspecified `jc69` and K2P + Γ with *α* = 1.0); (b) sequence length to *L* = 500 bp (and 10,000 bp at 1k); (c) branch-length divergence to mean 0.15 (`rlen 0.001 0.15 2.0,` high divergence with ∼ 17% saturated pairs at 1k and ∼ 37% at 10k; plus mean 0.01 with `rlen 0.001 0.01 0.5` at 1k); and (d) tree topology to an unbalanced birth–death model (`bd{0.526/0.474})`.

• **Compared software and exactness protocol:** `bmel` v0.4.0 (commit `c6e7dae`, compiled natively with `BMEL_NATIVE=1` and GCC 13.3.0), `scikit-bio main` (0.7.5-dev, commit `bf6c552`, including parallel `bme/nni` from PR #2780 and `spr` from PR #2784, plus parallel canonical `nj;` note that the accuracy sweep in Section 6.3 evaluated canonical NJ under `scikit-bio` 0.7.3-dev, which produces identical topologies), FastME 2.1.6.3 (Lefort et al., 2015) (prebuilt Bioconda binary), and VeryFastTree 4.0.5 (Piñeiro and Pichel, 2024) (prebuilt Bioconda binary executed with default SH-like local branch supports). All distance-based methods used identical Jukes–Cantor (or K2P + Γ_1_) pairwise distances clamped at `max_dist=5.0` with `neg_as_zero=False.` For isolated BNNI/BSPR benchmarks, a single shared starting tree was precomputed via `scikit-bio` NJ at *n* ∈ {1k, 2k, 5k, 10k} and supplied identically to every refinement engine.

• **Representative tool invocation commands:** Using placeholder paths `alignment.fasta`, `distances.phy`, `start.nwk`, and `tree.nwk` (with *T* = 16 threads unless otherwise specified), the exact command lines and Python API calls executed across benchmarks were:

– *AliSim (IQ-TREE 3*.*1*.*4):*

~~~
iqtree3 --alisim out -m JC -t RANDOM{yh/10000} -rlen 0.001 0.05 1.0 \
  --length 2000 --seed 12345 -af fasta -nt 16 -redo -quiet
(substituting -m “GTR{1/4/1/1/4/1}+F{0.3/0.2/0.2/0.3}+G4{1.0}” for GTR + Γ_4_ and -t “RANDOM{bd{0.526/0.474}/10000}” for birth–death trees).
~~~

– *FastME 2.1.6.3:*

~~~
fastme -i distances.phy -o tree.nwk -m B -T 16
~~~

(adding -n -s for BNNI+BSPR, or replacing -m B with -m N for NJ and -m I for BioNJ); isolated refinement used:

~~~
fastme -i distances.phy -u start.nwk -o tree.nwk -n -T 16 (or -s for BSPR).
~~~

– *VeryFastTree 4.0.5:*

~~~
VeryFastTree -nt -threads 16 -quiet -out tree.nwk alignment.fasta
~~~

(adding -gtr on GTR + Γ_4_ alignments).

– *bmel v0.4.0 (CLI equivalent to our Python benchmark calls):*

~~~
bmel -i alignment.fasta --metric jc69 --max-dist 5.0 --keep-neg \
  --threads 16 -o tree.nwk
~~~

(adding `--radius 10` for bounded-radius sparse BME; `--nni --spr --spr-radius 8 --batch` for batched refinement; `--divide 5000 --nni --batch` for divide-and-conquer; `--metric k2p --gamma 1.0` for K2P+Γ_1_; and `-i distances.phy --init-tree start.nwk --nni or --spr` for isolated refinement).

– *scikit-bio (main, Python API):*

~~~
dm = DistanceMatrix.read(“distances.phy”, format=“phylip_dm”,
  verify=False, layout=“square”, strict=False)
bme(dm, neg_as_zero=False); nj(dm)
nni(start_tree, dm, balanced=True, neg_as_zero=False)
spr(start_tree, dm, balanced=True, neg_as_zero=False)
~~~

• **Evaluation metrics:** Wall-clock load, compute-only, and total process time; isolated process peak resident set size (RSS); exact global Pauplin tree length *L*(*T* ) computed in float64; and exact *O*(*n*) normalized Robinson–Foulds distance (nRF; Robinson and Foulds, 1981) against the simulated ground-truth tree (and against scikit-bio float64 BME for exactness verification) using deterministic 128-bit split hashing.

## Software Availability

All algorithms presented in this work are implemented in the open-source, BSD-3-licensed Python/Cython library and command-line tool `bmel` (https://github.com/qiyunzhu/bmel), with NumPy as its sole hard dependency (evaluated here at v0.4.0, commit c6e7dae). All simulation drivers, benchmark scripts, dataset manifests, raw benchmark tables, and figure-generation code are archived in the companion reproducibility repository `bmel-paper` (https://github.com/qiyunzhu/bmel-paper, archive v0.1.0).

## Author Contributions

Q.Z. conceived the study, formulated the central problem of eliminating quadratic memory from Balanced Minimum Evolution, defined the research scope and evaluation strategy, guided all algorithmic, software-architecture, and benchmarking decisions, provisioned computational resources, critically reviewed all mathematical derivations, software implementations, and empirical results, revised and approved the manuscript, and assumes full responsibility for the accuracy and integrity of the work. Large language model (LLM) agents provided extensive computational assistance across mathematical derivation, implementation, benchmarking, auditing, and drafting under Q.Z.’s continuous supervision, as detailed in the AI Disclosure below.

## AI Disclosure

This work was conducted through an iterative human–AI collaboration between Q.Z. and **Gemini 4 Neon** accessed via the **Antigravity** desktop application, which served as the primary AI system throughout the project. Under Q.Z.’s continuous direction and review, Gemini 4 Neon assisted across four complementary roles: (i) algorithmic design, formal mathematical proofs, prior-art literature review, and manuscript drafting and typesetting; (ii) implementation, Cython/OpenMP optimization, and unit testing of the `bmel` package (as well as baseline BSPR optimization in `scikit-bio`); (iii) execution of simulation, scalability, accuracy, and refinement benchmarks and generation of figures in `bmel-paper;` and (iv) independent read-only mathematical refereeing and benchmark reproducibility auditing. In addition, Google Search (AI Mode) and ChatGPT (multiple generations and variants) were used for literature search and technical consultation. All research goals, methodological choices, and scientific claims were directed and verified by Q.Z.; mathematical correctness and software fidelity were validated through formal review, automated test suites, exact topological and objective-value parity checks against FastME 2.0 and `scikit-bio,` and independent audits of all raw benchmark data and code. Q.Z. takes full human authorship accountability for all content in this manuscript.

## Acknowledgements

This work was supported in part by the complimentary access to Google Antigravity to accelerate scientific workflows.

