## Supplementary for "Linear-Space, Asymptotically Faster Balanced Minimum Evolution for Million-Taxon Phylogenetics"


Qiyun Zhu


Version 1 — December 21, 2026

#### Contents



**S1 Derivation of Exact Balanced Branch Lengths from $\boldsymbol{\delta}_2$ Alone** **2**

**S2 Proof of Theorem 1: $\Omega(n^2)$ Lower Bound for Single-Pass Exact BME** **2**

**S3 Proof of Theorem 2: Matrix-Free Exact BME Complexity on Yule and Aldous Trees** **5**

**S4 Proof of Theorem 3: Bounded-Radius Key-Set Closure and Error Analysis** **6**

**S5 Exactness of Matrix-Free BNNI and Heavy-Light BSPR** **8**

**S6 Derivation of the Pauplin Internal-Clade Telescoping Identity** **9**

**S7 Proof of Theorem 5: Virtual-Anchor Exact Additive Recovery and Non-Expansive Noise** **10**

### S1 Derivation of Exact Balanced Branch Lengths from $\boldsymbol{\delta}_2$ Alone

In Desper and Gascuel (2002) (Eqs. 3–4 with $\lambda = 1/2$; Main Text Eqs. (4)–(5)), the Pauplin balanced length of an external branch incident to leaf $x \geq 1$ (with parent $p$ and sibling $s$) is

$$l(x) = \frac{1}{2}\bigl(\delta_{x^{\mathrm{L}},\, s^{\mathrm{L}}} + \delta_{x^{\mathrm{L}},\, p^{\mathrm{U}}} - \delta_{s^{\mathrm{L}},\, p^{\mathrm{U}}}\bigr). \tag{S1}$$

By the definition of $\boldsymbol{\delta}_2$ ($\delta_2^{\mathrm{L}}(x) = \delta_{x^{\mathrm{L}},s^{\mathrm{L}}}$, $\delta_2^{\mathrm{U}}(x) = \delta_{x^{\mathrm{L}},p^{\mathrm{U}}}$, and $\delta_2^{\mathrm{U}}(s) = \delta_{s^{\mathrm{L}},p^{\mathrm{U}}}$), this immediately yields

$$l(x) = \frac{1}{2}\bigl(\delta_2^{\mathrm{L}}(x) + \delta_2^{\mathrm{U}}(x) - \delta_2^{\mathrm{U}}(s)\bigr). \tag{S2}$$

For an internal branch connecting internal node $x \geq 1$ (with children $a = \mathrm{left}(x)$, $b = \mathrm{right}(x)$) to parent $p$ (with sibling $s$ and upper complement $p^{\mathrm{U}}$), the classical formula uses four distant-3 corner distances:

$$l(x) = \frac{1}{4}\bigl(\delta_{a^{\mathrm{L}},\, s^{\mathrm{L}}} + \delta_{a^{\mathrm{L}},\, p^{\mathrm{U}}} + \delta_{b^{\mathrm{L}},\, s^{\mathrm{L}}} + \delta_{b^{\mathrm{L}},\, p^{\mathrm{U}}}\bigr) - \frac{1}{2}\bigl(\delta_{s^{\mathrm{L}},\, p^{\mathrm{U}}} + \delta_{a^{\mathrm{L}},\, b^{\mathrm{L}}}\bigr). \tag{S3}$$

Applying the dyadic averaging identity $\delta_{x^{\mathrm{L}},Y} = \frac{1}{2}(\delta_{a^{\mathrm{L}},Y} + \delta_{b^{\mathrm{L}},Y})$ with $Y = s^{\mathrm{L}}$ and $Y = p^{\mathrm{U}}$, the four distant-3 terms collapse exactly into two $\boldsymbol{\delta}_2$ entries:

$$\begin{gathered}
\frac{1}{4}\bigl(\delta_{a^{\mathrm{L}},\, s^{\mathrm{L}}} + \delta_{b^{\mathrm{L}},\, s^{\mathrm{L}}}\bigr) = \frac{1}{2}\,\delta_{x^{\mathrm{L}},\, s^{\mathrm{L}}} = \frac{1}{2}\,\delta_2^{\mathrm{L}}(x), \\
\frac{1}{4}\bigl(\delta_{a^{\mathrm{L}},\, p^{\mathrm{U}}} + \delta_{b^{\mathrm{L}},\, p^{\mathrm{U}}}\bigr) = \frac{1}{2}\,\delta_{x^{\mathrm{L}},\, p^{\mathrm{U}}} = \frac{1}{2}\,\delta_2^{\mathrm{U}}(x).
\end{gathered}$$

Since $\delta_{s^{\mathrm{L}},p^{\mathrm{U}}} = \delta_2^{\mathrm{U}}(s)$ and $\delta_{a^{\mathrm{L}},b^{\mathrm{L}}} = \delta_2^{\mathrm{L}}(a)$, we obtain the exact $\boldsymbol{\delta}_2$-only internal branch formula:

$$l(x) = \frac{1}{2}\bigl(\delta_2^{\mathrm{U}}(x) + \delta_2^{\mathrm{L}}(x) - \delta_2^{\mathrm{U}}(s) - \delta_2^{\mathrm{L}}(a)\bigr). \tag{S4}$$

Finally, for the absorbed root taxon 0 incident to root node 0 (with children $a = \mathrm{left}(0)$, $b = \mathrm{right}(0)$ and $0^{\mathrm{U}} = \{0\}$), we have $\delta_2^{\mathrm{U}}(a) = \delta_{a^{\mathrm{L}},0^{\mathrm{U}}}$, $\delta_2^{\mathrm{U}}(b) = \delta_{b^{\mathrm{L}},0^{\mathrm{U}}}$, and $\delta_2^{\mathrm{L}}(a) = \delta_{a^{\mathrm{L}},b^{\mathrm{L}}}$, giving

$$l(0) = \frac{1}{2}\bigl(\delta_2^{\mathrm{U}}(a) + \delta_2^{\mathrm{U}}(b) - \delta_2^{\mathrm{L}}(a)\bigr). \tag{S5}$$

All $2n - 3$ exact balanced branch lengths therefore require $O(n)$ time and zero $\Delta$ or distant-3 entries.

### S2 Proof of Theorem 1: $\Omega(n^2)$ Lower Bound for Single-Pass Exact BME

*Proof.* Fix a power of two $m = 2^h \geq 4$ and let $n = 2m + 3$. Construct a stream of $n$ taxa whose first $2m$ taxa induce a symmetric unrooted binary tree $T_{2m}$ consisting of a central edge $e_0 = (r_A, r_B)$ separating two complete balanced binary subtrees $A$ and $B$ of $m$ leaves each (so every leaf in $A$ sits at depth $h$ from $r_A$ with weight $2^{-h}$, and every leaf in $B$ sits at depth $h$ from $r_B$ with weight

$2^{-h}$). Let $D^{(0)}$ be the additive metric on $T_{2m}$ with uniform unit edge lengths $l^{(0)}(e) = 1$ for every edge (so all entries are integers representable in $O(\log n)$ bits, all leaves of $A$ are equidistant from $r_A$ at distance $h$, and all leaves of $B$ are equidistant from $r_B$ at distance $h$); fixing a sufficiently small constant $\varepsilon$ (e.g., $\varepsilon = 1/16$) ensures that the topology $T_{2m}$ is uniquely determined under any perturbation $|E_{i,j}| \leq \varepsilon$.

Pair the leaves of $A$ into $m/2$ cherries $(a_{2r-1}, a_{2r})$ and the leaves of $B$ into $m/2$ cherries $(b_{2s-1}, b_{2s})$. For each of the $(m/2)^2 = \Theta(n^2)$ independent binary signs $\sigma_{r,s} \in \{-1, +1\}$ ($1 \leq r, s \leq m/2$), add $+\sigma_{r,s}\varepsilon$ to $(d_{a_{2r-1},b_{2s-1}}, d_{a_{2r},b_{2s}})$ and $-\sigma_{r,s}\varepsilon$ to $(d_{a_{2r-1},b_{2s}}, d_{a_{2r},b_{2s-1}})$. Because every branch of $D^{(0)}$ has length 1 and $\varepsilon = 1/16$, the perturbed matrix $D = D^{(0)} + E$ remains a strictly positive metric with $O(\log n)$-bit rational entries.

Because every cherry in $A$ and $B$ assigns equal weight $2^{-h}$ to its two sibling leaves, every balanced average $\delta_{X,Y}$ in $T_{2m}$ where $X$ contains a full cherry or $Y$ contains a full cherry experiences exact cancellation of $E$. In particular, *all* $3(2m-2)$ entries of $\boldsymbol{\delta}_2$ in $T_{2m}$ (indeed, all entries of $\Delta$ except leaf-to-leaf pairs across $A \times B$) are completely invariant to all $2^{(m/2)^2}$ choices of $\sigma$.

At step $2m+1$, an adversary selects an arbitrary query pair $(r^*, s^*)$ by setting taxon $2m+1$ to attach symmetrically at the midpoint of the terminal edge leading to leaf $a_{2r^*}$ (yielding $A'$ with two sibling terminal edges of length $1/2$, preserving equidistant distance $h$ from $r_A$ to every leaf in $A'$), changing the weights of cherry $(a_{2r^*-1}, a_{2r^*})$ within $A'$ from $(2^{-h}, 2^{-h})$ to $(2^{-h}, 2^{-(h+1)})$—a weight difference of $2^{-(h+1)}$. At step $2m+2$, the adversary symmetrically attaches taxon $2m+2$ at the midpoint of the terminal edge leading to leaf $b_{2s^*}$ (yielding $B'$ with equidistant distance $h$ from $r_B$), creating an identical weight difference of $2^{-(h+1)}$ in cherry $(b_{2s^*-1}, b_{2s^*})$ within $B'$ (Figure S1). Across the $2 \times 2$ checkerboard block $(r^*, s^*)$, the perturbation shifts the distant-1 average $\delta_{A',B'}$ across $e_0$ by

$$+\big(2^{-(h+1)}\big)\big(2^{-(h+1)}\big)\,\sigma_{r^*,s^*}\,\varepsilon = +\,2^{-(2h+2)}\,\sigma_{r^*,s^*}\,\varepsilon \neq 0.$$

More directly, let $A_1$ and $A_2$ be the two basal child subtrees of $r_A$ in $A'$, with $a_{2r^*} \in A_1$. Because leaf depths inside $A_1$ are $h-1$, the exact **distant-2 entry** $\delta_{A_1,B'}$ in $\boldsymbol{\delta}_2$ shifts by $+2^{-(2h+1)}\sigma_{r^*,s^*}\varepsilon$ (around $\delta^{(0)}_{A_1,B'} = 2h+1$), whereas $\delta_{A_2,B'} = 2h+1$ and $\delta_{A_1,A_2} = 2h$ shift by 0.

Finally, to establish the lower bound even for algorithms that output *only the discrete BME topology* (never printing $\boldsymbol{\delta}_2$), append a final taxon $q = 2m+3$ whose distances to all previously seen leaves are

$$d(q, i) = \begin{cases} d^{(0)}(r_A, i) + c_0 & \text{for all } i \in A', \\ d^{(0)}(r_A, i) + c_0 + \eta & \text{for all } i \in B', \end{cases}$$

with a fixed constant $\eta$ satisfying $\varepsilon \ll \eta \ll 1$ (e.g., $\eta = 1/4$, $\varepsilon = 1/16$) and $c_0 = 1$, keeping $D$ a strictly positive metric with $O(\log n)$-bit entries. Because every leaf of $A'$ sits at distance $h$ from $r_A$, we have $\delta_{q,A_1} = \delta_{q,A_2} = h + c_0$ identically and $\delta_{q,B'} = h + 1 + c_0 + \eta$. Applying Main Text Eq. (6)

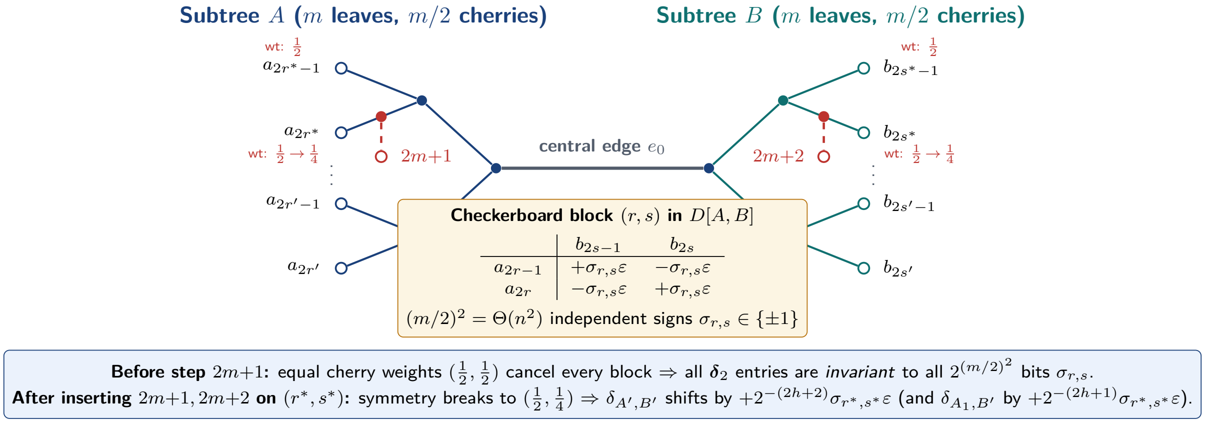


Figure S1: **Information-theoretic construction for the $\Omega(n^2)$ single-pass streaming lower bound (Theorem 1, Supplementary Note S2).** Two balanced subtrees $A$ and $B$ of $m = 2^h$ leaves each contain $m/2$ cherries, permitting $(m/2)^2 = \Theta(n^2)$ independent sign bits $\sigma_{r,s} \in \{-1, +1\}$ encoded as zero-row-sum, zero-column-sum $2 \times 2$ checkerboard perturbations in $D[A, B]$. Before step $2m + 1$, every balanced subtree average in $\boldsymbol{\delta}_2$ cancels all perturbations identically. Inserting two adversarial taxa $2m + 1$ and $2m + 2$ onto leaves $a_{2r^*}$ and $b_{2s^*}$ breaks cherry symmetry on an arbitrary pair $(r^*, s^*)$, exposing $\sigma_{r^*,s^*}$ in the distant-2 entry $\delta_{A_1,B'}$ (and flipping the insertion branch of a final taxon $2m + 3$), proving that exact single-pass streaming BME requires $\Omega(n^2)$ bits of working state.

at internal vertex $r_A$ (incident subtrees $A_1, A_2, B'$):

$$
\begin{aligned}
L(T_{q \to (r_A, B')}) - L(T_{q \to (r_A, A_1)}) &= \frac{1}{4}\big(\delta_{A_1,A_2} + \delta_{q,B'} - \delta_{A_2,B'} - \delta_{q,A_1}\big) = \frac{1}{4}\,\eta > 0, \\
L(T_{q \to (r_A, B')}) - L(T_{q \to (r_A, A_2)}) &= \frac{1}{4}\big(\delta_{A_2,A_1} + \delta_{q,B'} - \delta_{A_1,B'} - \delta_{q,A_2}\big) = \frac{1}{4}\,\eta - 2^{-(2h+3)}\sigma_{r^*,s^*}\varepsilon > 0,
\end{aligned}
$$

so the $+\eta$ offset strictly penalizes branch $(r_A, B')$ (and every edge deeper inside $A_1, A_2$, or $B'$ incurs an additional step penalty of at least $\frac{1}{4} - O(\varepsilon) > 0$), leaving $(r_A, A_1)$ and $(r_A, A_2)$ as the sole two candidate optimal branches. Their exact insertion-length difference is

$$
L(T_{q \to (r_A, A_2)}) - L(T_{q \to (r_A, A_1)}) = \frac{1}{4}\big(\delta_{A_1,B'} - \delta_{A_2,B'}\big) = +\,2^{-(2h+3)}\,\sigma_{r^*,s^*}\,\varepsilon.
$$

Hence taxon $2m + 3$ uniquely attaches to $(r_A, A_1)$ if $\sigma_{r^*,s^*} = +1$ and uniquely attaches to $(r_A, A_2)$ if $\sigma_{r^*,s^*} = -1$, revealing the single queried bit $\sigma_{r^*,s^*}$. By an information-theoretic encoding argument (and equivalently one-way communication complexity of the INDEX problem over $(m/2)^2$ bits, which extends the bound to bounded-error randomized streaming algorithms as well), any single-pass streaming algorithm that discards rows $0 \dots 2m - 1$ before seeing taxa $2m + 1, 2m + 2, 2m + 3$ and reproduces exact $\boldsymbol{\delta}_2$ or the exact Desper–Gascuel taxon-addition BME topology must retain at least $(m/2)^2 = \Omega(n^2)$ bits of working memory. $\square$

### S3 Proof of Theorem 2: Matrix-Free Exact BME Complexity on Yule and Aldous Trees

**Correctness.** When taxon $k$ is inserted on $e^* = (t, \mathrm{par}(t))$ of $T_k$, every unaffected $\boldsymbol{\delta}_2$ entry lies entirely within $T_{\text{low}}$ or $T_{\text{up}}$ without its path crossing $e^*$. For any affected distant-2 pair $(X, Y)$ where $k$ enters $Y$ (so $e^*$ lies strictly inside $Y$ and $X$ lies on one side of $e^*$), the subtree $Y_0$ on the further end of $e^*$ relative to $Y$ is identically the complementary side of $e^*$: $Y_0 = T_{\text{low}}$ whenever $X \subset T_{\text{up}}$, and $Y_0 = T_{\text{up}}$ whenever $X \subset T_{\text{low}}$. Because Step 3 computes exact leaf-to-$A$ and leaf-to-$B$ balanced averages via Main Text Eq. (3) and propagates them bottom-up (plus top-down along the spine from root 0 to $\mathrm{par}(t)$) via Main Text Eq. (2), every $\boldsymbol{\delta}_2$ entry receives the exact update of Desper and Gascuel (2002) (Main Text Eq. (7)). Induction on $k$ together with deterministic preorder tie-breaking in Step 2 guarantees identical tree topology and identical branch lengths (Supplementary Note S1) for any symmetric finite matrix $D$.

**Expected smaller-side size $\mathbb{E}[s_k]$ on Yule–Harding trees.** Let $M = k + 1$ be the leaf count of $T_{k+1}$ after inserting taxon $k$ into $T_k$. Under the sampling-consistent Yule–Harding model (Aldous, 1996) with random taxon insertion order, $T_{k+1}$ is exchangeable over its $M$ leaves, so taxon $k$ is distributed as a uniformly random leaf of $T_{k+1}$. Let $C$ denote the sibling clade of taxon $k$ in the rooted Yule tree $T_{k+1}$ (whose parent clade has size $m = |C| + 1 \in \{2, \ldots, M\}$).

In a rooted Yule tree on $M$ leaves, the expected number of internal clades of size $m$ ($2 \leq m \leq M - 1$) is $\frac{2M}{m(m+1)}$, and the root clade ($m = M$) occurs with count 1. Conditional on a clade having size $m$, the Yule split $(L, R)$ is uniform on $\{1, \ldots, m - 1\}$:

- For $c = 1$ ($m = 2$, a cherry): the expected number of cherries is $\frac{2M}{2 \cdot 3} = \frac{M}{3}$ (McKenzie and Steel, 2000), and each cherry contains 2 leaves, so $\Pr(|C| = 1) = \frac{2}{3}$ (and hence $\Pr(s_k = 1) \geq \frac{2}{3}$, approaching $\frac{2}{3}$ as $M \to \infty$).

- For $2 \leq c \leq M - 2$ ($m = c + 1$): a size-$m$ clade splits as $(1, m - 1)$ or $(m - 1, 1)$ with probability $\frac{2}{m-1} = \frac{2}{c}$, giving

  $$\Pr(|C| = c) = \frac{2}{(c+1)(c+2)} \cdot \frac{2}{c} = \frac{4}{c(c+1)(c+2)} \qquad (2 \leq c \leq M - 2),$$

  where $s_k = \min(c, M - 1 - c) \leq c$.

- For the root-singleton case $c = M - 1$ ($m = M$): the root splits as $(1, M - 1)$ or $(M - 1, 1)$ with probability $\frac{2}{M-1}$, placing a single leaf in the singleton child, so $\Pr(|C| = M - 1) = \frac{2}{M(M-1)}$. (Indeed, $\frac{2}{3} + \sum_{c=2}^{M-2} \frac{4}{c(c+1)(c+2)} + \frac{2}{M(M-1)} = 1$ identically.) Upon unrooting $T_{k+1}$, removing taxon $k$ leaves the internal edge separating the two basal children $(C_1, C_2)$ of $C$, so $s_k = \min(|C_1|, |C_2|) \leq \frac{M-1}{2}$.

Combining all three cases and telescoping gives

$$
\begin{aligned}
\mathbb{E}[s_k] &\leq \frac{2}{3} + \sum_{c=2}^{M-2} c \cdot \frac{4}{c(c+1)(c+2)} + \frac{2}{M(M-1)} \cdot \frac{M-1}{2} \\
&= \frac{2}{3} + 4 \sum_{c=2}^{M-2} \left( \frac{1}{c+1} - \frac{1}{c+2} \right) + \frac{1}{M} = \frac{2}{3} + 4 \left( \frac{1}{3} - \frac{1}{M} \right) + \frac{1}{M} = 2 - \frac{3}{k+1} < 2.
\end{aligned} \tag{S6}
$$

Summing Step 3's $O(s_k \cdot k)$ work over $k = 3, \ldots, n-1$ therefore yields expected total time $\sum_{k=3}^{n-1} O(\mathbb{E}[s_k] \cdot k) = O(n^2)$ on Yule–Harding trees.

**Expected smaller-side size $\mathbb{E}[s_k]$ on Aldous $\beta = -1$ trees.** Under Aldous's $\beta = -1$ (Aldous branching) model (Aldous, 1996), a clade of size $m \geq 2$ splits into sizes $(j, m-j)$ with probability $q_m(j) = \frac{1}{2H_{m-1}} \cdot \frac{m}{j(m-j)}$, where $H_r = \sum_{i=1}^{r} 1/i = \ln r + O(1)$. Tracing a uniformly random leaf $k$ from the root of $T_M$ down to its parent cherry defines a Markov chain on clade sizes: from size $m$, the leaf enters a child of size $j \in \{1, \ldots, m-1\}$ with probability $\frac{j}{m} \cdot 2q_m(j) = \frac{1}{H_{m-1}(m-j)}$. Let $h(m) = \mathbb{E}[|C| \mid |T| = m]$ denote the expected rooted sibling-clade size of a uniformly random leaf in an $m$-leaf $\beta = -1$ tree. Conditioning on the first step from $m$: if $j = 1$ (probability $\frac{1}{H_{m-1}(m-1)}$), the sibling clade has size $m-1$, contributing $1/H_{m-1}$; if $2 \leq j \leq m-1$, the random leaf recurses into an independent $\beta = -1$ subtree of size $j$, yielding the exact recurrence

$$
h(m) = \frac{1}{H_{m-1}} \left( 1 + \sum_{j=2}^{m-1} \frac{h(j)}{m-j} \right).
$$

Testing $h(m) = c \ln m + O(1)$ gives $\sum_{j=2}^{m-1} \frac{\ln j}{m-j} = H_{m-1} \ln m - \int_0^1 \frac{-\ln x}{1-x} \, dx + o(1) = H_{m-1} \ln m - \frac{\pi^2}{6} + o(1)$, yielding $c = \frac{6}{\pi^2}$ and hence $h(M) = \frac{6}{\pi^2} \ln M + O(1) = \Theta(\log k)$. Because the unrooted smaller-side size satisfies $s_k \leq |C|$ at every level (including the root, where $s_k \leq (M-1)/2 < |C|$), we obtain $\mathbb{E}[s_k] \leq h(M) = \frac{6}{\pi^2} \ln M + O(1) = O(\log k)$ (and similarly $\mathbb{E}[s_k] = \Theta(\log k)$). Summing $O(s_k \cdot k)$ over $k$ yields $O(n^2 \log n)$ expected total time—a full $\log n$ factor faster than classical $\Delta$-based BME, whose expected average leaf depth / pairwise path length under $\beta = -1$ is $\Theta(\log^2 k)$, giving $O(n^2 \log^2 n)$ total Step 3 time.

### S4 Proof of Theorem 3: Bounded-Radius Key-Set Closure and Error Analysis

**Monotonic key-set closure.** Define the subtree distance $p_{\text{sub}}(X, Y)$ between two disjoint subtrees $X$ and $Y$ as the number of edges on the unique path separating their root vertices in $T$. When taxon $k$ is inserted onto branch $e^* = (t, \text{par}(t))$ (creating link node $\ell$ and leaf $k$):

- For any two existing disjoint subtrees $(X, Y)$ on the *same* side of $e^*$, their connecting path does not pass through $e^*$, so $p_{\text{sub}}(X, Y)$ is unchanged and $\delta_{X,Y}$ is unchanged.

- For any existing pair $(X, Y)$ straddling $e^*$, subdividing $e^*$ by $\ell$ increases $p_{\mathrm{sub}}(X, Y)$ by exactly 1. Consequently, no pair previously outside $\Delta_r$ can ever enter $\Delta_r$; pairs transitioning from $r$ to $r + 1$ are evicted.

- For every newly formed pair involving $\ell$ or $k$ within distance $r$: (a) any pair $(\{k\}, X)$ is read directly from $\boldsymbol{\delta}^{(k)}$ (computed in Step 1); (b) for $X \subset T_{\mathrm{up}}$, the new lower subtree $\ell^{\mathrm{L}} = T_{\mathrm{low}} \cup \{k\}$ satisfies $p_{\mathrm{sub}}^{\mathrm{post}}(\ell^{\mathrm{L}}, X) = p_{\mathrm{sub}}^{\mathrm{pre}}(T_{\mathrm{low}}, X) \leq r$, so $\delta_{\ell^{\mathrm{L}}, X} = \frac{1}{2}(\delta_{T_{\mathrm{low}}, X} + \delta_{k,X})$ uses strictly pre-insertion entries already in $\Delta_r$ and $\boldsymbol{\delta}^{(k)}$; and (c) symmetrically for $X \subset T_{\mathrm{low}}$, the new upper subtree $t_{\mathrm{new}}^{\mathrm{U}} = T_{\mathrm{up}} \cup \{k\}$ satisfies $p_{\mathrm{sub}}^{\mathrm{post}}(t_{\mathrm{new}}^{\mathrm{U}}, X) = p_{\mathrm{sub}}^{\mathrm{pre}}(T_{\mathrm{up}}, X) \leq r$.

- For an existing affected pair $(X, Y)$ at distance $d = p_{\mathrm{sub}}(X, Y) \leq r$ (where $k$ enters $Y$ on $e^*$ with far-side subtree $Y_0 \subset Y$ at post-insertion distance $p_{Y,Y_0} \geq 2$), the pre-insertion path from $\mathrm{root}(X)$ to $\mathrm{root}(Y_0)$ passes through $\mathrm{root}(Y)$ and has length

  $$p_{\mathrm{sub}}^{\mathrm{pre}}(X, Y_0) = d + p_{Y,Y_0} - 1 \geq d.$$

  Thus $\delta_{X,Y_0}$ resides in $\Delta_r$ if and only if $p_{Y,Y_0} \leq r - d + 1$, in which case Main Text Eq. (7) is applied directly; updates with $p_{Y,Y_0} \geq r - d + 2$ are truncated with zero reads of $D$.

Hence $\Delta_r$ maintains the exact key set $\{2 \leq p_{\mathrm{sub}}(X, Y) \leq r\}$ inductively. Whenever $r \geq n - 1$ (exceeding tree diameter), no pair is ever evicted or truncated, so bounded-radius sparse BME is algebraically identical to exact Desper–Gascuel BME.

**Per-update exponential attenuation and cumulative residual-diameter bound.** For finite $r$, an entry $\tilde{\delta}_{X,Y}$ at distance $d = p_{\mathrm{sub}}(X, Y) \leq r$ omits only Step 3 updates whose insertion occurs at post-insertion distance $p_{Y,Y_0} \geq r - d + 2$ inside $Y$. Because each single omitted update carries factor $2^{-p_{Y,Y_0}}$ and $|\delta_{k,X} - \delta_{X,Y_0}| \leq \mathrm{diam}(D)$, every individual omitted update perturbs $\tilde{\delta}_{X,Y}$ by at most $2^{-(r-d+2)}\mathrm{diam}(D)$—attenuating by $1/2$ per topological hop down to at most $2^{-r}\mathrm{diam}(D)$ at the $\boldsymbol{\delta}_2$ layer ($d = 2$).

Cumulatively across $n$ insertions, however, worst-case simultaneous long-branch additions across all $2^r$ leaves at depth $r$ inside a complete binary subtree $Y$ can sum to $2^r \cdot 2^{-(r+1)}L = \frac{1}{2}L = \Omega(\mathrm{diam}(D))$. Instead, the exact cumulative error of $\tilde{\delta}_{X,Y}$ at $d = 2$ is characterized structurally: once the depth-$(r - 1)$ trunk of $Y$ is populated (partitioning $Y$ into residual subclades $\{Z_j\}$ at depth $r - 1$ with balanced weights $w_Y(Z_j)$ summing to 1), subsequent insertions inside each $Z_j$ are omitted, so $\tilde{\delta}_{X,Y}$ retains an early-taxon convex average $\tilde{\delta}_{X,Z_j}$ across each $Z_j$ rather than the final balanced average $\delta_{X,Z_j}$. By convexity of Pauplin weights, $|\tilde{\delta}_{X,Z_j} - \delta_{X,Z_j}| \leq \mathrm{diam}(Z_j)$, yielding the cumulative bound

$$\left|\tilde{\delta}_{X,Y} - \delta_{X,Y}\right| \leq \sum_j w_Y(Z_j)\,\mathrm{diam}(Z_j), \tag{S7}$$

which is small on deep biological phylogenies under random taxon order (where deep residual subclades at depth $r - 1 \geq 9$ have small internal diameter).

### S5 Exactness of Matrix-Free BNNI and Heavy-Light BSPR

**Matrix-free BNNI 5-region update.** After swapping $B \leftrightarrow C$ across internal branch $e = (u, v)$ separating $(A, B)$ and $(C, D)$, let $S = \arg\min\{|B \cup C|, |A \cup D|\}$. One single pass over $D[S, T \setminus S]$ simultaneously computes all four cross-boundary leaf vectors: $\delta_{\cdot,B}$ and $\delta_{\cdot,C}$ for leaves in $A \cup D$, and $\delta_{\cdot,A}$ and $\delta_{\cdot,D}$ for leaves in $B \cup C$. Propagating these bottom-up in $O(n)$ time supplies all five affected regions of $\boldsymbol{\delta}_2$ and $\boldsymbol{\delta}_3$: (1) the swapped branch $e$ itself, (2) branches incident to $u$ and $v$, (3) distant-3 corners bridging across $u$ or $v$, (4) entries strictly inside $A \cup D$ whose upward complement exchanged $B \leftrightarrow C$, and (5) entries strictly inside $B \cup C$ whose upward complement exchanged $A \leftrightarrow D$. Crucially, for any bridging corner such as $(A_1, B \cup D)$ across $u$ (where $A_1 \subset A$ previously faced $C \cup D$ and now faces $B \cup D$), the linear cancellation identity

$$\delta^{\text{new}}_{A_1, B \cup D} = \delta^{\text{old}}_{A_1, C \cup D} + \frac{1}{2}(\delta_{A_1,B} - \delta_{A_1,C})$$

updates every bridging corner in $O(1)$ using strictly the pre-swap $\boldsymbol{\delta}_3$ value and the propagated vectors from $D[B \cup C, A \cup D]$—never requiring $D[A, D]$ or $D[B, C]$. All remaining updates follow Desper and Gascuel (2002) (Eq. 18) in $O(1)$ per node.

**Heavy-light stack bound for BSPR Pass 1 (Theorem 4).** Let $f(u)$ be the peak number of simultaneously active row buffers required by Pass 1 on a subtree $u$ with $m_u \geq 1$ leaves (Sethi and Ullman, 1970). For a leaf ($m_u = 1$), $f(u) = 1$. For an internal node $u$ with heavy child $h$ ($m_h \geq m_\ell$) and light child $\ell$ ($m_\ell \leq m_u/2$), Pass 1 computes $h$ first using $f(h)$ buffers, retains 1 buffer for $\mathbf{r}(h)$, and computes $\ell$ using $f(\ell)$ buffers, so

$$f(u) = \max\big(f(h),\, 1 + f(\ell)\big).$$

By induction on $m_u$, we prove $f(u) \leq \lfloor \log_2 m_u \rfloor + 1$:

- $f(h) \leq \lfloor \log_2 m_h \rfloor + 1 \leq \lfloor \log_2 m_u \rfloor + 1$.
- Since $m_\ell \leq m_u/2$, $1 + f(\ell) \leq 1 + \lfloor \log_2(m_u/2) \rfloor + 1 = \lfloor \log_2 m_u \rfloor + 1$.

Because root 0 has $m_0 = n - 1$ leaves, Pass 1 never holds more than $\lfloor \log_2(n-1) \rfloor + 1$ row buffers simultaneously. On a caterpillar (comb) tree, every light child has $m_\ell = 1$, so $f(u) = 2$ for all $n$.

**Move-set completeness and Pass 2 space/time bounds (Theorem 4).** Every valid unrooted SPR move in Hordijk and Gascuel (2005) cuts a branch incident to some internal node $u$, pruning one of the three subtrees incident to $u$—$u^{\text{L}}_{\text{L}}$, $u^{\text{L}}_{\text{R}}$, or $u^{\text{U}}$—and regrafting it onto a branch strictly inside one of the other two incident subtrees (excluding adjacent trivial regrafts). These six directed prune-to-target pairs partition cleanly into two disjoint sets:

1. **Pass 1 (2 classes):** Pruning $u^{\text{L}}_{\text{L}}$ (with $W_0 = u^{\text{L}}_{\text{R}}$) and regrafting inside $u^{\text{U}}$, and symmetrically pruning $u^{\text{L}}_{\text{R}}$ (with $W_0 = u^{\text{L}}_{\text{L}}$) and regrafting inside $u^{\text{U}}$. Both require strictly $(\mathbf{r}(u_{\text{L}}), \mathbf{r}(u_{\text{R}}))$,

which are simultaneously live at node $u$ in Pass 1.

2. **Pass 2 (4 classes):** Pruning $u^{\mathrm{U}}$ and regrafting inside $u^{\mathrm{L}}_{\mathrm{L}}$ or $u^{\mathrm{L}}_{\mathrm{R}}$ (2 classes, including root leaf $0^{\mathrm{U}} = \{0\}$ at $u = 0$), and pruning $u^{\mathrm{L}}_{\mathrm{L}}$ to regraft inside its sibling $u^{\mathrm{L}}_{\mathrm{R}}$ (with $W_0 = u^{\mathrm{U}}$) and symmetrically $u^{\mathrm{L}}_{\mathrm{R}} \to u^{\mathrm{L}}_{\mathrm{L}}$ (2 classes). All four require strictly $\delta_{u^{\mathrm{U}},v^{\mathrm{L}}}$ ($v \in u^{\mathrm{L}}$), $\delta_{u^{\mathrm{L}}_{\mathrm{R}},v^{\mathrm{L}}}$ ($v \in u^{\mathrm{L}}_{\mathrm{L}}$), and $\delta_{u^{\mathrm{L}}_{\mathrm{L}},v^{\mathrm{L}}}$ ($v \in u^{\mathrm{L}}_{\mathrm{R}}$).

In Pass 2, we maintain two global length-$N$ arrays: `comp` (initialized at root 0 with $\delta_{0^{\mathrm{U}},v^{\mathrm{L}}}$ via a single bottom-up pass over row $D[0, \cdot]$) and `cross`. Visiting internal nodes $u$ in preorder, because $u^{\mathrm{L}}_{\mathrm{L}}$ and $u^{\mathrm{L}}_{\mathrm{R}}$ are strictly disjoint node-index sets:

- Computing $\delta_{u^{\mathrm{L}}_{\mathrm{R}},v^{\mathrm{L}}}$ ($v \in u^{\mathrm{L}}_{\mathrm{L}}$) and $\delta_{u^{\mathrm{L}}_{\mathrm{L}},v^{\mathrm{L}}}$ ($v \in u^{\mathrm{L}}_{\mathrm{R}}$) into `cross` requires reading $D[u^{\mathrm{L}}_{\mathrm{L}}, u^{\mathrm{L}}_{\mathrm{R}}]$ ($|u^{\mathrm{L}}_{\mathrm{L}}| \cdot |u^{\mathrm{L}}_{\mathrm{R}}|$ entries) plus $O(|u^{\mathrm{L}}|)$ bottom-up propagation.

- Evaluating all four Pass 2 move classes inside $u^{\mathrm{L}}$ via Hordijk and Gascuel (2005) Eq. (5) traverses $u^{\mathrm{L}}$ in $O(|u^{\mathrm{L}}|)$ time using `comp` and `cross`.

- Updating `comp` in place via Main Text Eq. (16) overwrites $\texttt{comp}[v]$ for $v \in u^{\mathrm{L}}_{\mathrm{L}}$ with $\delta_{u^{\mathrm{U}}_{\mathrm{L}},v^{\mathrm{L}}}$ and for $v \in u^{\mathrm{L}}_{\mathrm{R}}$ with $\delta_{u^{\mathrm{U}}_{\mathrm{R}},v^{\mathrm{L}}}$ in $O(|u^{\mathrm{L}}|)$ time, immediately preparing both children for preorder recursion.

Sequential working memory in Pass 2 is strictly $O(n)$ (two length-$N$ arrays). Total Pass 2 time across all internal nodes $u$ is

$$\sum_{u \text{ internal}} \Big( |u^{\mathrm{L}}_{\mathrm{L}}| \cdot |u^{\mathrm{L}}_{\mathrm{R}}| + O(|u^{\mathrm{L}}|) \Big) = \binom{n-1}{2} + O\left( \sum_{i=1}^{n-1} \eta_i \right) = O(n^2)$$

even on a maximally unbalanced comb tree (where $\sum \eta_i = O(n^2)$). Together, Pass 1 and Pass 2 evaluate 100% of valid unbounded BSPR moves in $O(n^2)$ time per round and $O(n \log n)$ sequential working memory.

### S6 Derivation of the Pauplin Internal-Clade Telescoping Identity

Let $A$ be a clade rooted at internal node $a \geq 1$ (with children $L, R$ and external complement $R_{\text{out}} = a^{\mathrm{U}}$) inside a binary tree $T$. Summing the exact $\boldsymbol{\delta}_2$-only branch lengths (Eqs. S2–S4) over every node $v \in A \setminus \{a\}$ gives

$$\sum_{v \in A \setminus \{a\}} l_T(v) = \frac{1}{2} \sum_{v \in A \setminus \{a\}} \left( \delta_2^{\mathrm{U}}(v) - \delta_2^{\mathrm{U}}(\text{sib}(v)) \right) + \frac{1}{2} \sum_{v \in A \setminus \{a\}} \delta_2^{\mathrm{L}}(v) - \frac{1}{2} \sum_{\substack{v \in A \setminus \{a\} \\ v \text{ internal}}} \delta_2^{\mathrm{L}}(\text{left}(v)).$$

In the first sum, every pair of siblings $(x, y)$ strictly inside $A$ (including $x = L, y = R$) appears together, and $\left( \delta_2^{\mathrm{U}}(x) - \delta_2^{\mathrm{U}}(y) \right) + \left( \delta_2^{\mathrm{U}}(y) - \delta_2^{\mathrm{U}}(x) \right) = 0$. Hence **every $\delta_2^{\mathrm{U}}(\cdot)$ term (all terms involving $R_{\text{out}}$) cancels identically**.

In the remaining two sums, every internal node $u \in A$ (including $a$) has two children $(c_1, c_2)$ with $\delta_2^{\mathrm{L}}(c_1) = \delta_2^{\mathrm{L}}(c_2) = \delta_{c_1^{\mathrm{L}}, c_2^{\mathrm{L}}}$, contributing $+1 \cdot \delta_{c_1^{\mathrm{L}}, c_2^{\mathrm{L}}}$ from the first sum and $-\frac{1}{2}\delta_{c_1^{\mathrm{L}}, c_2^{\mathrm{L}}}$ from the second sum for $u \neq a$, leaving $+\frac{1}{2}\delta_{c_1^{\mathrm{L}}, c_2^{\mathrm{L}}}$ for every internal node $u \in A \setminus \{a\}$ and $+1 \cdot \delta_{L^{\mathrm{L}}, R^{\mathrm{L}}}$ for $u = a$. On the other hand, Pauplin's formula restricted strictly to leaf pairs $\{i, j\} \subset A$ (retaining the degree-2 clade root vertex $a$, so $p_{i,j}(A) = p_{i,j}(T)$) satisfies

$$L_{\mathrm{int}}(A) = \sum_{u \in A \text{ internal}} \frac{1}{2}\, \delta_{\mathrm{left}(u)^{\mathrm{L}},\, \mathrm{right}(u)^{\mathrm{L}}}.$$

Subtracting the extra $\frac{1}{2}\delta_{L^{\mathrm{L}}, R^{\mathrm{L}}} = \frac{1}{2}\delta_2^{\mathrm{L}}(L)$ at root $a$ yields the exact $O(n)$ identity:

$$L_{\mathrm{int}}(A) = \sum_{v \in A \setminus \{a\}} l_T(v) - \frac{1}{2}\, \delta_2^{\mathrm{L}}(L). \tag{S8}$$

### S7 Proof of Theorem 5: Virtual-Anchor Exact Additive Recovery and Non-Expansive Noise

*Proof of (1): Exact Additive Recovery.* Suppose $D$ is an additive tree metric on an unrooted binary tree $T^*$ with edge lengths $l^*(\cdot) > 0$. By consistency of BME (Desper and Gascuel, 2002), the backbone tree $T_B$ reconstructed on any subset $B$ of taxa recovers the exact induced subtree $T^*|_B$ with exact path lengths. Moreover, for every query $q \notin B$, because $D$ is strictly additive on $T^*$, placing $q$ onto $T_B$ by minimizing exact Pauplin length $L(T_B + q)$ uniquely selects the true backbone branch $e = (a_V, a_U)$ of $T_B$ onto which $q$'s path attaches in $T^*$ (since every alternative branch adds a strictly positive excess path length to $L$; Desper and Gascuel, 2002).

Consider any backbone branch $e = (a_V, a_U)$ of $T_B$ separating $e^{\mathrm{U}}$ (above $a_V$) and $e^{\mathrm{L}}$ (below $a_U$). For any leaf $x \in e^{\mathrm{L}}$ and any query $q \in C_e$ whose true attachment point in $T^*$ lies on the path between $a_V$ and $a_U$, additivity gives $d(q, x) = d^*(q, a_U) + d^*(a_U, x)$. Taking the balanced average over $x \in e^{\mathrm{L}}$ (using $\sum_{x \in e^{\mathrm{L}}} w_{e^{\mathrm{L}}}(x) = 1$) gives

$$d(U, q) \equiv \delta_{q, e^{\mathrm{L}}} = d^*(q, a_U) + \sum_{x \in e^{\mathrm{L}}} w_{e^{\mathrm{L}}}(x)\, d^*(a_U, x) = d^*(q, a_U) + r_U^*.$$

If $e^{\mathrm{L}}$ is a single leaf ($a_U$ is that leaf), then $r_U^* = 0$. If $e^{\mathrm{L}}$ is internal with basal subtrees $L, R$ meeting at $a_U$, then for every $x \in L, y \in R$, $d(x, y) = d^*(a_U, x) + d^*(a_U, y)$, so

$$\delta_2^{\mathrm{L}}(\mathrm{left}(e)) = \delta_{L,R} = \sum_{x \in L} w_L(x)\, d^*(a_U, x) + \sum_{y \in R} w_R(y)\, d^*(a_U, y) = 2 \sum_{z \in e^{\mathrm{L}}} w_{e^{\mathrm{L}}}(z)\, d^*(a_U, z) = 2r_U^*,$$

confirming $r_U^* = \frac{1}{2}\delta_2^{\mathrm{L}}(\mathrm{left}(e)) = r_U$ exactly. Identically, $d(V, q) = d^*(q, a_V) + r_V$ with $r_V = \frac{1}{2}\delta_2^{\mathrm{U}}(\mathrm{sib}(e))$ (and $r_V = 0$ for root branch $e = 0$, where $V = 0^{\mathrm{U}} = \{0\}$), and for $d(V, U) = \delta_{e^{\mathrm{U}}, e^{\mathrm{L}}} = d^*(a_V, a_U) + r_U + r_V$: when $e \geq 1$, $\delta_{e^{\mathrm{U}}, e^{\mathrm{L}}} = \frac{1}{2}(\delta_2^{\mathrm{L}}(e) + \delta_2^{\mathrm{U}}(e))$; when $e = 0$, $\delta_{0^{\mathrm{U}}, 0^{\mathrm{L}}} = \frac{1}{2}(\delta_2^{\mathrm{U}}(\mathrm{left}(0)) + \delta_2^{\mathrm{U}}(\mathrm{right}(0)))$ (Main Text Eq. (19)). In every case, $d(V, U) - r_U - r_V = l(e)$

identically.

Therefore, the augmented distance matrix on $\{V, U\} \cup C_e$ is an *exact additive tree metric* corresponding to the induced subtree of $T^*$ on branch $e$ plus $C_e$, with two extra pendant stems of lengths $r_V$ and $r_U$ appended to endpoints $a_V$ and $a_U$. Because $(V, U)$ are pinned into every recursive backbone, no subproblem ever accumulates more than two virtual anchors (preserving strictly $O(n)$ working memory across all recursion depths). By induction on recursion depth, solving $\{V, U\} \cup C_e$ recovers the exact local topology and exact branch lengths (with terminal branches $l_{\text{loc}}(V) = l^*(e_V) + r_V$ and $l_{\text{loc}}(U) = l^*(e_U) + r_U$). Subtracting $r_V$ and $r_U$ upon splicing restores every edge length of $T^*$ identically. $\square$

*Proof of (2): Non-Expansive Noise Propagation.* Let $D = D^* + E$ with $\|E\|_\infty = \max_{i,j} |E_{i,j}|$, and let $\delta^*$ denote the noiseless balanced distance evaluated on the same anchor subtree topology. At recursion depth 1, every virtual-anchor distance is a convex combination of entries of $D$ with positive Pauplin weights summing to 1:

$$\tilde{\delta}_{q,e^{\text{L}}} - \delta^*_{q,e^{\text{L}}} = \sum_{x \in e^{\text{L}}} w_{e^{\text{L}}}(x)\, E_{q,x} \implies \left|\tilde{\delta}_{q,e^{\text{L}}} - \delta^*_{q,e^{\text{L}}}\right| \leq \sum_{x \in e^{\text{L}}} w_{e^{\text{L}}}(x) \|E\|_\infty = \|E\|_\infty,$$

and identically $|\tilde{\delta}_{e^{\text{U}},e^{\text{L}}} - \delta^*_{e^{\text{U}},e^{\text{L}}}| \leq \|E\|_\infty$. By induction on recursion depth $d$, every deeper virtual-anchor distance is again a convex combination of level-$(d-1)$ distances (each with error at most $\|E\|_\infty$), so $|\tilde{\delta} - \delta^*| \leq \|E\|_\infty$ holds uniformly at all depths $d \geq 1$. $\square$
